# Bruges-la-Morte: The second plague pandemic in a medieval metropolis

**DOI:** 10.64898/2026.12.03.768039

**Authors:** Maxime Poulain, Emily Gaul, Mathijs Speecke, Nandy Dolman, Jessica Wittebroodt, Caitlin A. Mitchell, Tatiana Tondini, Amélie Chimènes, José Utge, Céline Bon, Jelle De Mulder, Cosimo Posth, Maria A. Spyrou

**Author notes:** share first authorship (Maxime Poulain, Emily Gaul).

## Abstract

Ancient DNA research has substantially advanced our understanding of the second plague pandemic. Yet, significant geographic gaps in the archaeogenetic record limit the reconstruction of the pandemic’s spatiotemporal dynamics, such as the geographic reach of individual outbreaks and the routes through which the disease spread. Here, we present nine *Yersinia pestis* genome-wide datasets from medieval and early modern Bruges, providing the first high-coverage data from Belgium. Metagenomic screening of individuals from two parish cemeteries revealed the presence of multiple pathogens in this medieval metropole, including *Treponema pallidum*, *Escherichia coli*, human parvovirus B19 and hepatitis B virus. Notably, we detect a high frequency of *Y. pestis* infection, reaching 25% in one cemetery, despite sampling being restricted to attritional burial contexts. The recovered genomes comprised four distinct strains, enabling their association with multiple outbreaks in Bruges spanning approximately two centuries. In addition, the analysis of previously unrecognized archival sources provides the first quantitative data on medieval plague mortality in the city. These records reveal multiple mortality peaks during the 14^th^ and 15^th^ centuries but provide no evidence for sex selectivity or a consistent overrepresentation of younger individuals, the latter contrasting with what has previously been observed for some European epidemic cemeteries associated with the second plague pandemic. Together, this study integrates genomic, archival, and archaeological evidence to reveal the temporal, spatial, and social dimensions of plague recurrence in a major medieval commercial center.

## Introduction

In recent years, ancient DNA (aDNA) research has greatly advanced our understanding of the evolutionary history of *Yersinia pestis*, the etiological agent of plague. The emergence of the Black Death (1338–53) is known to have been preceded by a major diversification event, likely in Central Asia, from where the pathogen rapidly disseminated across Eurasia and parts of Africa (1–3). This initial expansion was followed by centuries of recurrent plague epidemics, collectively referred to as the second plague pandemic, which continued into the 19^th^ century (4).

The second plague pandemic represents the most intensively sampled period in the archaeogenetic record from a pathogen genomic perspective, owing in part to the readily identifiable mass graves associated with plague outbreaks and the wealth of available historical sources (4). Consequently, more than 100 *Y. pestis* genomes from the second pandemic have been published to date (3, 5), providing insights into broad patterns of genetic diversity and genomic change throughout this period. The phylogeny of the second pandemic comprises several well-dated clades associated with major historical outbreaks, including the Black Death and subsequent *pestis secunda* (1356–66) (6–10). A later diversification event, termed the ‘Little Polytomy’, gave rise to multiple lineages that persisted over subsequent centuries. Among these, clades associated with the Thirty Years’ War (1618–48) and the Plague of Marseille (1720–22) provide well-dated reference points along branches 1A2 and 1A1, respectively (8, 11–14).

Nevertheless, most published genomes remain poorly resolved temporally, with broad radiocarbon dating intervals limiting their association with specific historical outbreaks. Efforts on more integrated approaches combining genomic, archaeological, and historical evidence are beginning to show potential in refining these chronological estimates and establish more precise links between ancient genomes and documented epidemic events (3). Furthermore, historical and aDNA studies have largely considered infectious diseases in isolation, leaving the extent to which other pathogens co-circulated with *Y. pestis* during plague outbreaks poorly understood (15). Ancient metagenomics offers a framework particularly well suited to addressing this gap, enabling the simultaneous screening of individuals for a broad spectrum of human pathogens and thereby providing a more comprehensive perspective on infectious disease burden in past populations (4, 16).

To this end, Bruges provides an important case study, given its prominent position within medieval international trade networks. Strategically situated at the intersection of terrestrial and maritime trading routes, the city emerged as a major commercial center, linking northern and southern Europe as well as more distant regions through the exchange of bulk and luxury goods (17). Its subsequent economic decline and the transformation of the wider region into a theatre of conflict, particularly from the 16^th^ century onwards, contributed to the image of Bruges as a ‘dead’ city, immortalized as *Bruges-la-Morte* in Georges Rodenbach’s Symbolist novel (18). Paradoxically, this decline contributed to the exceptional preservation of its medieval past, both above and below ground, now protected as UNESCO world heritage. Because of this remarkable rise and fall, most historical research has thus far focused on Bruges’ economic development and financial system (19, 20) or on its diverse community of foreign traders (21, 22). Recent evidence shows that Bruges’ commercial role not only facilitated the circulation of humans and commodities, but inevitably also of disease, including parasites originating as far afield as West Africa (23, 24).

Here, we investigate the infectious disease landscape of Bruges during the second plague pandemic. We performed screening of non-targeted shotgun data generated for 50 individuals from two church cemeteries located in socially distinct quarters of the city. Both assemblages comprise attritional burials, with no prior archaeological evidence of epidemic mortality, providing an opportunity to investigate pathogen occurrence beyond contexts specifically associated with epidemic outbreaks. Metagenomic screening revealed evidence of a diverse range of human pathogens, while the recovery of nine genome-wide *Y. pestis* datasets provides new insights into the diversity and circulation of plague lineages in Bruges over approximately two centuries. By integrating these genomic data with high-resolution radiocarbon dating, archaeological evidence, and newly uncovered archival records, we provide an interdisciplinary perspective on the history of plague in the city and the broader infectious disease burden experienced by its inhabitants.

## Results

### Newly discovered data on mortality estimates in medieval Bruges

In Bruges, plague is documented for the first time in 1349, causing an estimated mortality of c. 30% (25, 26). The city continued to suffer recurrent epidemics in the centuries that followed (27–30). The last major outbreak occurred in 1666, when c. 35% of documented plague sufferers died, corresponding to roughly 4% of the total population, disproportionally affecting children and poorer working-class neighborhoods (29). Despite such detailed accounts for the beginning and end of the pandemic, the intervening centuries remain poorly characterized in terms of both absolute and relative plague mortality.

Here, we have identified a new fiscal series of inheritance taxes on the estates of citizens (burghers) of illegitimate birth (*bastaerden*) recorded in the Bruges city and *schout* (comital bailiff) accounts. The surviving records cover much of the period between the mid-14^th^ and 15^th^ centuries and document 790 taxable deaths in total. Since inheritance duties were typically collected shortly after death, these accounts provide a consistent and sensitive record of short-term mortality fluctuations (**Fig. 1** and **Dataset S1**).

**Figure 1.**
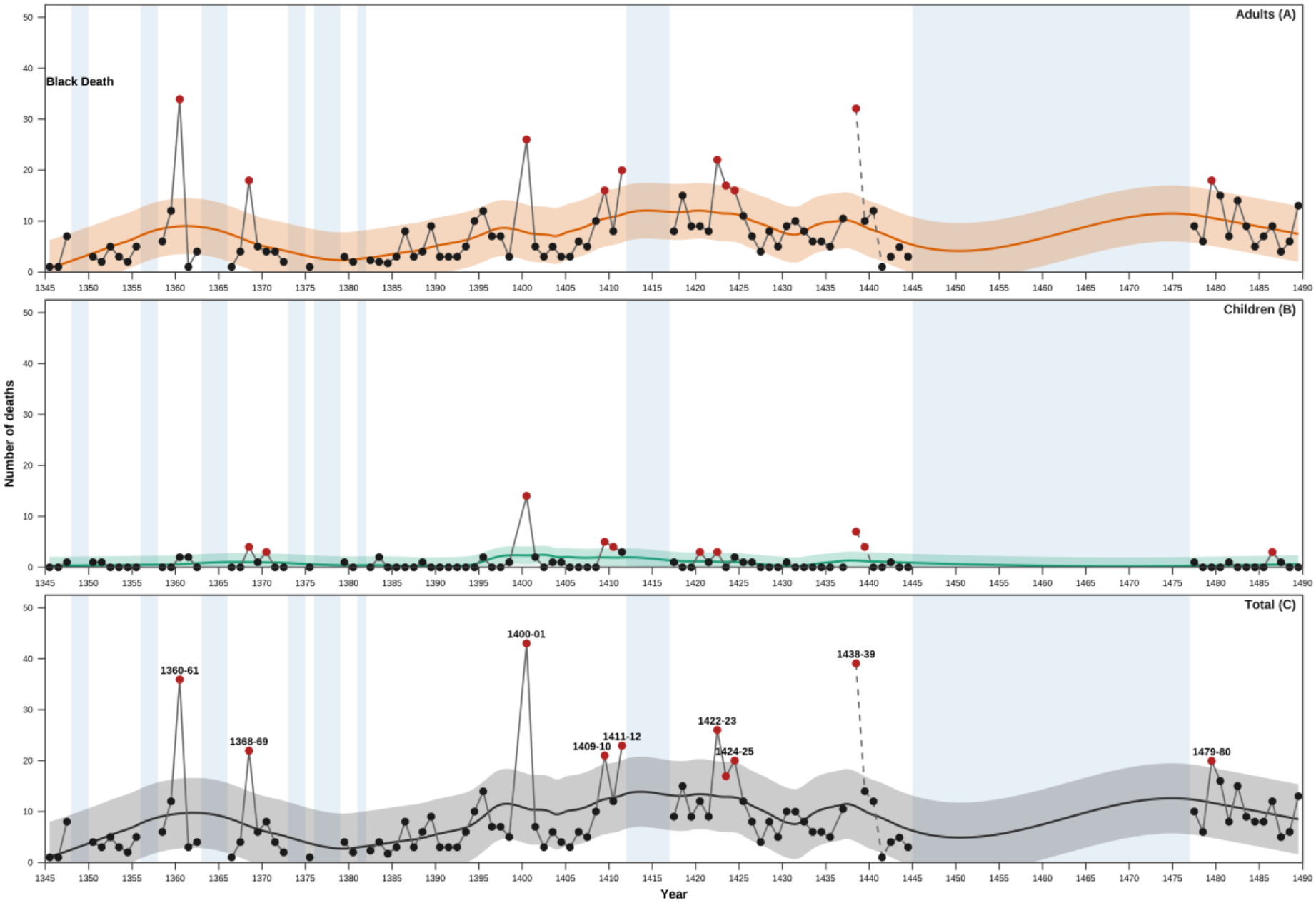
Annual number of deceased citizens (burghers) of illegitimate birth in Bruges, based on inheritance tax (1345–1490): city (solid line) and schout (dashed line) accounts. The top facet (A) represents deceased adults, the middle facet (B) deceased children, and the lower one (C) comprises all deaths. High-mortality years are highlighted in red. The LOESS trend depicts the underlying trajectory of mortality by smoothing year-to-year variability. The shaded ribbon shows ±1 SD around this trend. The blue intervals indicate the years for which data are missing.

Despite important data gaps—most notably for the plague years 1349–50 and 1381–82— mortality peaks in this series (in the years 1360–61, 1368–69, 1400–01, 1409–12, 1422– 25, and 1438–39) correspond to plague epidemics previously identified in historical research. While their mortality impact has long remained difficult to quantify, the outbreaks of 1360–61, 1400–01, and 1438–39 now stand out as the deadliest, with 36, 43, and 39 deaths, respectively. These figures represent only deceased *bastaerden* and therefore constitute a small subset of Bruges’ total population. Nevertheless, they correspond to mortality levels six to seven times higher than the normal annual baseline in this group (median = 6 deaths), indicating substantial demographic shocks.

Among the fiscal records, we find no evidence that plague outbreaks affected either men or women disproportionately during the recorded outbreaks, aligning with previous research on plague mortality and absence of sex selectivity (31–33). To explore age patterns, we identified younger individuals through onomastic markers, notably diminutive name forms (e.g. *Betkin* for *Elizabeth*) and explicit relational descriptions such as “child of”. On this basis, we find only limited evidence for age-selective mortality. Children and adolescents appear in higher relative numbers during the outbreaks of 1400–01 and 1438–39, and possibly also 1409–11. Otherwise, the age patterns do not mimic the overrepresentation of infants and young adults observed in some plague cemetery populations (32, 34). These findings should, however, be interpreted cautiously: the entire fiscal series contains only 790 recorded deaths across the surviving 14^th^- and 15^th^-century accounts, limiting the statistical power of demographic subgroup analyses.

### Archaeological context

Two cemetery sites in Bruges, associated with the Church of Our Lady and the Church of St Anne, were selected for aDNA analysis due to the distinct socio-economic features of the individuals buried there (**Fig. 2**). Importantly, both sites represent ordinary parish cemeteries rather than mass burial contexts associated with major epidemic outbreaks. Their selection was therefore intended to investigate collective disease burdens across different social groups within the city.

**Figure 2:**
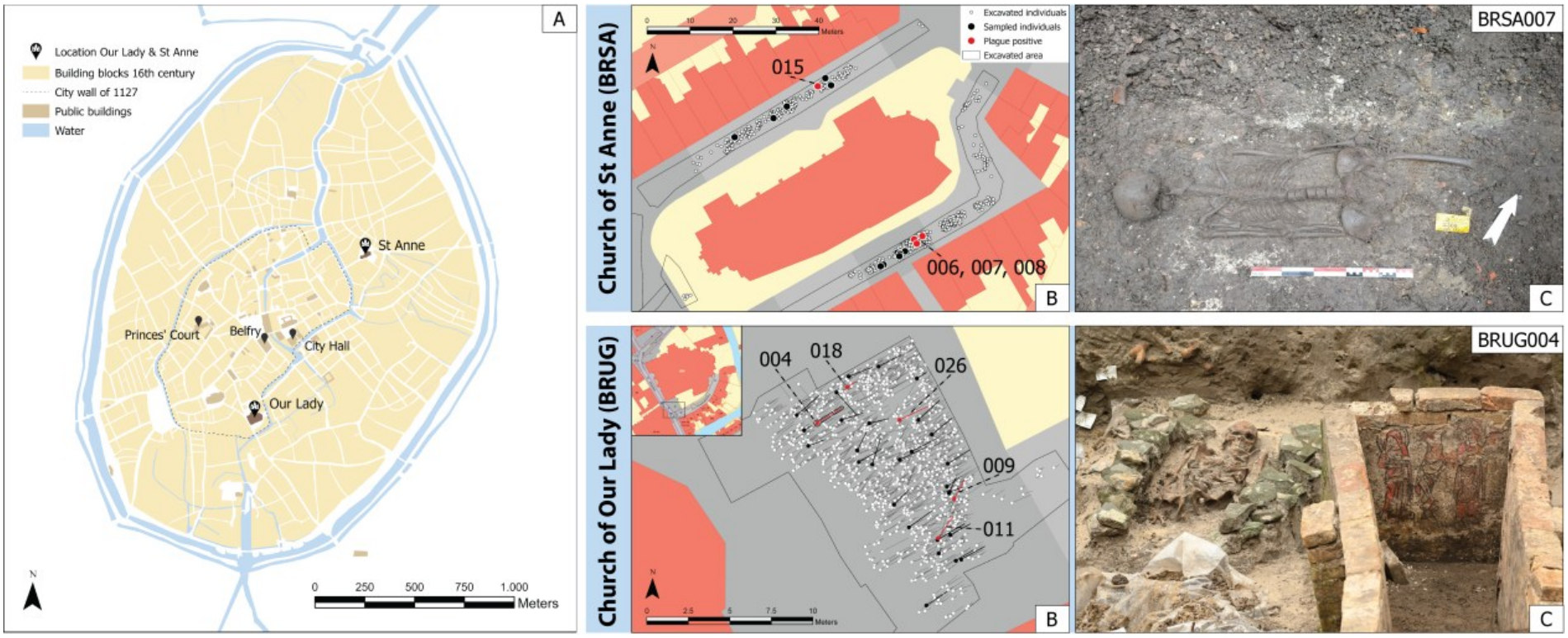
A: Medieval Bruges, with indication of the location of the churches of Our Lady and St Anne and major public buildings. B: On the excavation plans of both cemeteries, sampled individuals are displayed in black, with Y. pestis-positives highlighted in red. C: Above, individual BRSA007 is buried in a simple pit; the legs are cut by a more recent disturbance. Below, the picture shows the 14^th^-century painted brick tomb, in which individual BRUG004 was buried, and a non-analyzed individual in a stone-lined grave, dated to the 11^th^-12^th^ centuries. Both burial types are suggestive of high status. Map of Bruges by Mathijs Speecke. Excavation data by BAAC Vlaanderen and RAAP België, with base layer of the Large-Scale Reference File (GRB) by Digital Flanders Agency. Photographs: BRSA007 (RAAP België), BRUG004 (Paul De Graeve).

Between 2021–23, excavations were carried out to the south of the Church of Our Lady (35). Parts of its former cemetery came to light, which likely developed from the 9^th^ century onwards around a precursor of the current church (36). The cemetery remained in use until 1784, when Emperor Joseph II issued an edict prohibiting burial within the city limits. A total of 1,298 individuals were uncovered, most buried in pits or wooden coffins, while a small number were interred in painted brick burial cists dated to the 14^th^ century, indicative of higher-status individuals. The Our Lady parish encompassed both the elite town center and working-class neighborhoods in its periphery, therefore comprising a socially diverse population (37, 38).

The St Anne Church is of a more recent date, erected only in 1497 as a subsidiary church of the extramural Church of St Cross (39). However, the excavations of 2021–22 (40) have demonstrated that burials took place on the site prior to that date, likely around a noble residence known as the *Hof van Praet* (also called *Hof ter Vere*), which preceded the current ecclesiastical building. In total, 578 individuals were excavated. Although the area around St Anne’s had once been home to a few elite residences, at the time of its foundation it was largely a working-class neighborhood (41). Nearby, along the Jeruzalemstraat, there was also a significant concentration of brothels, which catered not only to local clientele but also to foreign merchants, including Hanseatic and Portuguese traders (42).

### High frequency of Y. pestis detection

A total of 50 individuals across the two cemeteries were selected for ancient DNA analysis, including 34 from the Church of Our Lady (BRUG) and 16 from the Church of St Anne (BRSA). Metagenomic screening of shotgun sequencing data, applying predefined criteria to assess aDNA authenticity (see Methods), yielded putative identifications of pathogenic taxa in 34 (68%) individuals (**Fig. 3** and **Dataset S2**). In line with previous ancient metagenomic studies (43, 44), viruses such as human parvovirus B19 (B19V) responsible for the so-called fifth disease, as well as hepatitis B virus (HBV) were amongst the most frequent detections, identified in 34% and 8% of the individuals, respectively.

**Figure 3:**
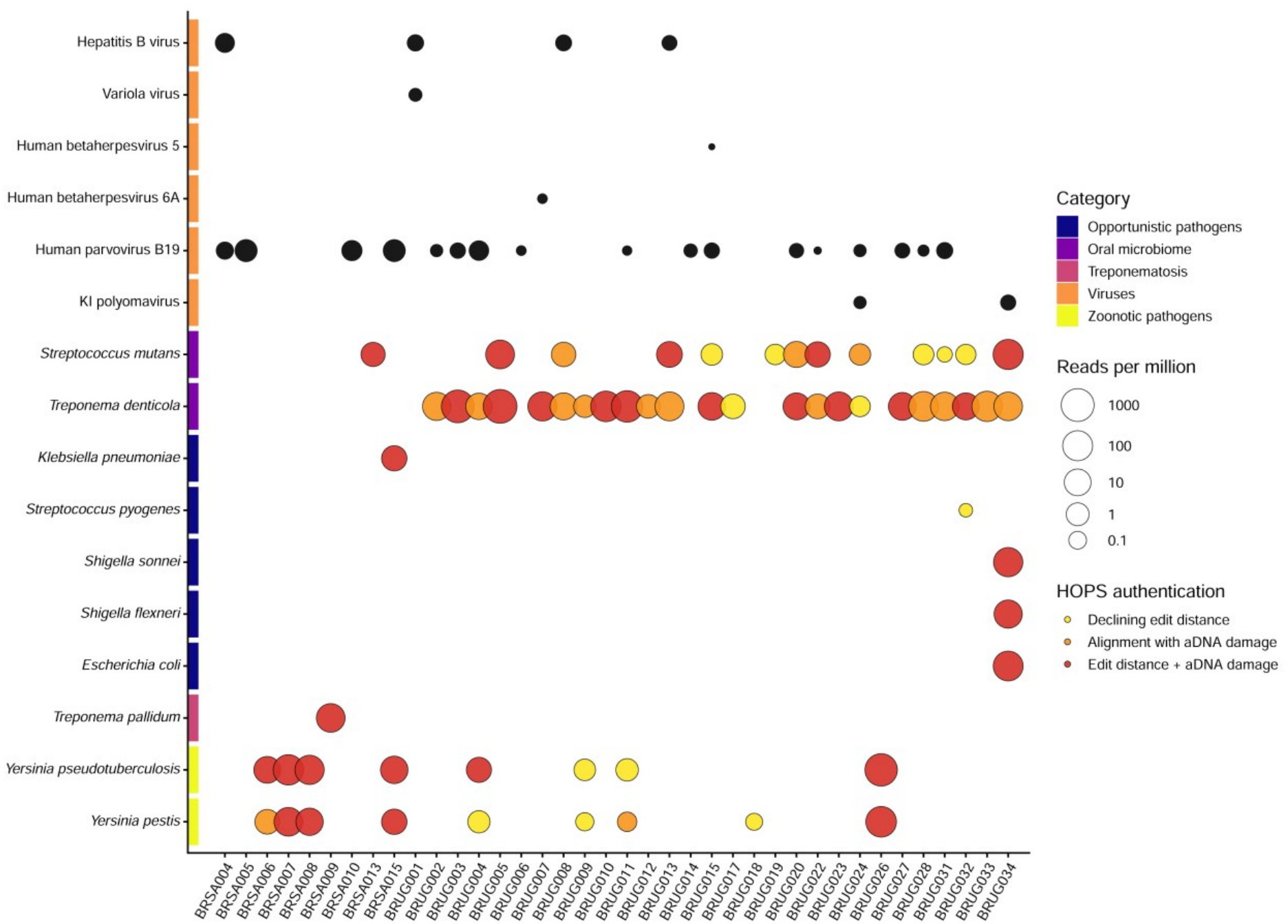
Overview of bacterial and viral taxa meeting the predefined criteria for ancient DNA authenticity. Point size reflects the number of sequences assigned to each taxon using MALT (86), normalized per million reads sequenced. Colors indicate the confidence level of bacterial taxonomic assignments determined using HOPS (88).

Consistent with the targeted sampling of teeth, oral pathogens were amongst the most frequently detected bacteria, particularly *Treponema denticola* (46%) associated with periodontal disease and *Streptococcus mutans* (26%) with dental caries. Furthermore, one individual (BRUG034) exhibited a high abundance of reads assigned to *Escherichia coli*. Although the available data were insufficient to determine whether the detected strain carried virulence factors indicative of pathogenic potential, its substantial representation within the dental pulp chamber would lend support to a potential systemic infection. One individual (BRSA009) additionally yielded a high proportion of sequences assigned to *Treponema pallidum*, thereby contributing a growing body of evidence for the circulation of treponemal diseases in post-contact Europe (16, 45). Finally, *Y. pestis* was detected in nine individuals (18%), exceeding the average detection rates previously reported for attritional burial contexts associated with the second plague pandemic in Cambridge (6.6%) (46) and Denmark (8.3%) (47).

### Demographic and chronological profiles of plague victims

For all putative plague victims, complementary osteological assessments, radiocarbon dating, and dietary isotope analyses were performed, with the results reported in **SI Appendix 1** and **Dataset S3**. These various sources of evidence were cross-checked to account for potential reservoir effects (48, 49) and collagen offsets (50) and exclude potential errors introduced by bone preservation, environmental contamination, or differences in sample pretreatment (**SI Appendix 2**).

The three oldest *Y. pestis* cases derive from the Church of Our Lady cemetery. BRUG004 is a young adult male buried in a painted brick grave, suggesting a high social status. BRUG018 and BRUG0026, respectively adolescent and adult males, were placed in a wooden coffin. When taking into account a *terminus post quem* of 1349 (start of the plague as documented through historical sources), the radiocarbon dates place these individuals in the mid- to second half of the 14^th^ century (BRUG004), mid-14^th^ century or late 14^th^ to early 15^th^ century (BRUG0026), and late 14^th^ to first half of the 15^th^ century (BRUG018).

Three more recent *Y. pestis-*positive individuals were found at the St Anne cemetery in separate pit graves located in close proximity to one another, namely one adult female (BRSA007), one male child (BRSA006), and one female child (BRSA008). To assess a potential maternal relationship, mitochondrial DNA haplogroups were determined from shotgun sequencing data (see Methods). The robust assignment of three distinct haplogroups (H1b, K2a, and U5b1b1a) argues against a shared maternal lineage. Radiocarbon dates obtained for BRSA006, BRSA007, and BRSA008 place these individuals in the mid-15^th^ century. Although not statistically combinable, multiple radiocarbon measurements obtained in different laboratories for BRSA007 verify this date. This timeframe is compatible with the historically documented plague outbreaks in Bruges during the mid-1400s, likely associated with the outbreak of 1438–39 or successive plague years.

The most recent *Y. pestis-*positive individuals are BRUG009, BRUG011, and BRSA015. Multiple probability peaks appear in their radiocarbon dates, providing only a broad dating between the late 15^th^ and first half of the 17^th^ century. For BRSA015, a young adult female, two combined samples refine this dating to 1500–1600 (77.1%) or 1615–39 (18.4%).

### Genomic evidence of four Y. pestis outbreaks in Bruges

All putative plague victims were subjected to whole-genome *Y. pestis* hybridization capture (51). Following enrichment, coverages ranged from 0.01x to 14x on the *Y. pestis* chromosome and 0.01x to 58x across the species-specific plasmids (**Dataset S4.2**). For samples with low endogenous *Y. pestis* DNA, infection was considered confirmed when reads mapped to each of the three virulence plasmids, thereby supporting plague as the cause of death in all nine examined cases. Five *Y. pestis* genomes with coverage ≥4x were incorporated into a maximum-likelihood phylogeny, alongside 125 modern and 71 second pandemic *Y. pestis* genomes (see Methods; **Fig. 4**, expanded tree in **SI Appendix S3.1**, coverages in **Dataset S4.1**). The expanding record of radiocarbon- and historically dated *Y. pestis* genomes of the second plague pandemic (3) provides a chronological framework against which these newly recovered genomes can be assessed. Their phylogenetic placement is used here to evaluate radiocarbon-based age estimates and refine the chronology of individual outbreaks through integration with the available archaeological and historical evidence.

**Figure 4:**
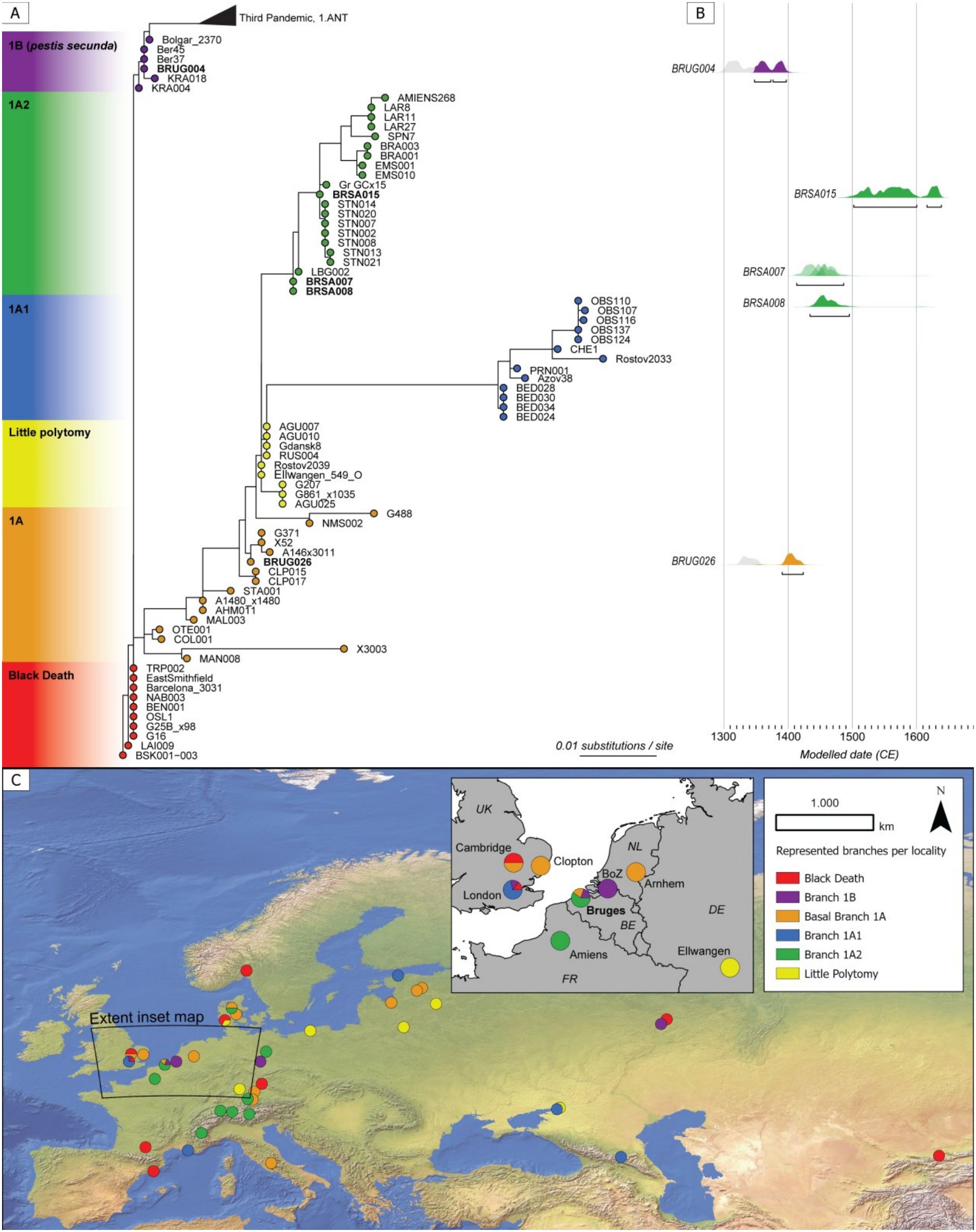
A: Maximum-likelihood phylogenetic tree of Bruges samples (BRUG and BRSA), together with previously published genomes (≥4x coverage). B: Radiocarbon dates were modelled using OxCal v4.4.4 (Bronk Ramsey 2021, with atmospheric data from 109) and indication of the 95.4% confidence interval. Multiple dates for BRSA007 are stacked, BRSA015 displays the combined dating interval. C: Map of the genomes included in the phylogeny (+ East Smithfield’s 1B strain) and their associated Y. pestis branches. Site locations are derived from the AncientMetagenomeDir (v24.09.0; 5). Base layers: Natural Earth, in public domain.

BRUG004 is phylogenetically positioned on branch 1B (3) and was found to be identical to a *pestis secunda* genome previously recovered from Bergen op Zoom, the Netherlands (Ber27 and Ber45: 52, 53). The Bergen op Zoom genomes have been linked to an outbreak of 1359 (54). The more basal KRA004 genome from the Krakauer Berg cemetery in Halle (Saale), Germany (9), is associated with a possible outbreak of 1356–57. The Bolgar_2370 genome, which is more derived, is dated somewhat later c. 1364 (7, 54). Bruges is known to have witnessed a particularly lethal summer of 1360, as evidenced by the mortality data (**Fig. 1**) and requests for the expansion of city cemeteries at that time (Lille, Archives départementales du Nord, B1596, fol. 3v°), making this the most likely date for the plague outbreak associated with individual BRUG004.

BRUG026 falls within branch 1A and post-dates genomes which have been associated with the *pestis tertia/quarta* of the late 14^th^ century (3). It occupies a basal position within a clade occupied by three genomes previously recovered from Denmark (X52, A146x3011, and G371; 47, 55). X52 derives from the Sct Trinitatis/Drotten cemetery in Viborg and dates to 1421–69 (95.4% probability), recalibrated from the date reported in (55). A146x3011 from the Sejet cemetery dates very similarly to 1424–74 (95.4% probability). The reported radiocarbon estimate for G371, from the Tirup cemetery (1224– 80; 95.4% probability), can be excluded, as its phylogenetic position within this clade instead supports a 15^th^-century date (47). The *terminus ante quem* of 1425 proposed by radiocarbon dating for BRUG026 is consistent with its basal positioning relative to these Danish genomes.

All genomes from Bruges-St Anne can be placed on the 1A2 branch (3). The oldest genome on this branch known thus far, was the one from Landsberg am Lech, Germany (LBG002: 8). Bayesian radiocarbon modelling by Keller et al. (3) resulted in a dating between 1460–1522, with historical sources suggesting further refinement to post-1509. BRSA007 and BRSA008 represent a single strain that predates LBG002. Their radiocarbon dates overlap in the mid-15^th^ century.

Finally, BRSA015 is a descendant of LBG002 and ancestor to a clade associated with epidemic burials in Stans, Switzerland (STN: 44), tentatively dated to the mid-16^th^ century (3), and to a cluster of plague victims associated with the Thirty Years’ War in Brandenburg an der Havel, Germany (BRA: 8, 56, 57), Naturns, Italy (SPN: 12), Domat/Ems, Switzerland (EMS: 3), and Lariey and Amiens, France (LAR/AMIENS268: 13, 14), all securely dated to the 1620s-1630s. Given that BRSA015 is placed directly on the node leading to the abovementioned diversity, we used PhIRM (3) to refine its date based on radiocarbon modeling. Our analysis suggests a date in the first half of the 16^th^ century. Several plague outbreaks in Bruges are documented for the period, namely in 1518, 1524, 1530, 1542, 1544, 1545, 1546, 1548, and 1550 (29).

BRUG009, BRUG011, BRUG018, and BRSA006 were not incorporated in the phylogeny because of the limited recovery of genome-wide data, all below 0.5x coverage (**Dataset S4.1**). However, placement estimation using pathPhynder (58) suggests that BRSA006 falls with BRSA007 and BRSA008. For BRUG009 and BRUG011, Black Death, 1B, and 1A1 branch placements can be excluded due to conflicting SNPs (see **SI Appendix S3.3**).

## Discussion

As a major maritime hub connected to wider commercial networks and later as a crossroads of military movements, Bruges has played a largely unexplored role in the pathogen landscape of medieval and early modern Europe. The genomes in this study highlight the city’ s involvement in plague dispersal throughout the centuries, providing insight into the lineages circulating during successive outbreaks.

The *pestis secunda* outbreak constitutes the first resurgence of plague in Europe after the Black Death, hypothesized to have emerged from an endemic reservoir in south-central Germany (54, 59). The epidemic reached Bergen op Zoom in 1359 and London in 1361, although the exact route by which *Y. pestis* spread remains debated. The strong commercial connections between England and the Low Countries and the attribution of BRUG004 to the 1360 outbreak raise the possibility that Bruges may have served as an intermediary in the transmission of plague across the English Channel. Alternative routes, including transmission through Gascony (54, 59), remain plausible. Given the intensity of commercial exchange between these regions, coupled with the slow evolutionary rate of *Y. pestis*, distinguishing between these possible transmission pathways remains challenging.

Our study presents additional evidence of outbreaks to have affected the city in the 15^th^ and 16^th^ centuries. BRUG026 was radiocarbon dated to 1389–1425, and it occupies a basal position relative to a clade comprising three genomes recovered from Denmark. The two regions shared long-standing commercial and ecclesiastical ties, with Denmark functioning as a maritime gateway for the import of Baltic timber and other commodities (60–62).

The remaining Bruges genomes represent the most basally positioned genomes thus far reported for branch 1A2, a lineage detected at sites across Central Europe. The radiocarbon dates for BRSA006, BRSA007, and BRSA008 therefore have implications for the inferred timing of the emergence of branch 1A2, potentially refining the proposed chronology of the so-called ‘Little Polytomy’ and genomes deriving from it, such as LBG002 (8). The Little Polytomy has been previously dated between c. 1450–1500, possibly the early 1470s (3), although this later estimate falls beyond, or at the very upper limit of, the probability intervals obtained for the Bruges individuals. BRSA007 and BRSA008 are positioned approximately five SNPs away from the polytomy, yet Bayesian modelling of the radiocarbon dates using a KDE plot in an offset-free PhIRM (3) places the most recent date (BRSA008) within a 95.4% posterior credible interval of 1445–76, while others extend only into the 1450s–60s. Further chronological constraints are presented by the genome AGU007 from Vilnius, as well as identical strains recovered from Poland (Gdańsk8; 63) and Russia (RUS004; 3). Assuming a post-Columbian introduction of the treponemal co-infection identified in AGU007, this individual dates to 1493 at the earliest (16, 64–66). Its plague genome is positioned one SNP from the polytomy and is associated with branch 1A1. The available data do not exclude the possibility that branches 1A1 and 1A2 evolved at substantially different substitution rates following their divergence. Moreover, the genetic distance between BRSA007 and BRSA008 and LBG002, suggested to post-date 1509 (3), is limited by only two SNPs (**SI Appendix S3.2**). Even accounting for the highly variable substitution rate estimated during the second pandemic (1.29–28.07 years per substitution, 95% CI; 67), reconciling these historical and radiocarbon dates with the phylogenetic evidence remains challenging. As LBG002 derives from a mass grave in the lowest burial layer in the Landsberg am Lech cemetery’s stratigraphy (8), the possibility of burial prior to the construction of the chapel in the early 16^th^ century could be considered, similar to what has been demonstrated here for Bruges, however, such an interpretation remains speculative. The development of complementary approaches to refine the genetic relationship between strains alongside their inferred chronologies will be important for resolving these discrepancies.

Beyond dating, the archival records analyzed here provide an opportunity to assess the social and demographic impact of plague. Previous research has demonstrated mortality peaks in old children and young adults in some Black Death cemeteries compared to attritional graveyards (32, 34), while English chroniclers described the *pestis secunda* as the ‘mortality of the children’ (68, 69). A chronicler from Tournai, in the Low Countries, however, associated elevated mortality among people ‘under forty years of age and children’ with the *pestis tertia* of 1367 (70), suggesting that accounts differed as to which outbreak particularly affected younger age groups. Questions of selective mortality or absence thereof are difficult to address since the age distribution of the living population at the time of the epidemic is unknown. Moreover, such patterns may vary across space and time. The newly identified mortality data for Bruges provide no consistent evidence for an overrepresentation of younger individuals during the *pestis secunda* and *tertia* (**Fig. 1**), although such a pattern is apparent for some later outbreaks. We speculate this may reflect changes in the population’s age structure, potentially indicating a relatively young population in the 15^th^ century. A similar lack of consistent selective mortality across both sex and age has recently also been documented in late-medieval Douai (71). DeWitte and Wood (72) suggest that plague mortality may have been more strongly associated with frailty than with age, disproportionally affecting individuals with preexisting conditions, as indicated by skeletal lesions. Physiological stress is evident in many of the Bruges skeletons (**SI Appendix 1**), from signs of enamel hypoplasia to cribra orbitalia and abnormal porosity.

One of the *Y. pestis*-infected individuals, BRUG004, shows how the *pestis secunda* affected all socioeconomic classes, with burial in a painted tomb as an indication of high status. The location of the grave in Bruges’ urban core demonstrates that the plague hit all parishes of the town indiscriminately, although not necessarily in equal proportions. In relative terms, most *Y. pestis*-positive individuals derive from the St Anne cemetery within a working-class neighborhood (25% of sampled individuals, compared to 15% for Our Lady). Although this might represent sampling bias, as the relatively small sample size increases the likelihood that *Y. pestis* victims were inadvertently overrepresented among the individuals selected for analysis, Bruges’ detailed plague records of 1666 display a similar pattern (29).

The demonstrated burial of individuals prior to the construction of the St Anne church in 1497 raises questions regarding the possibility of an unknown plague cemetery within the city walls. We suspect that the destruction of the *Hof van Praet* at this location in the context of the Bruges uprising of 1436–38 (73) may have provided an opportunity to bury the many plague victims on the extensive grounds of this elite residence, which was uninhabited at that time. Alternatively, bodies would have had to be transported to the extramural Church of St Cross, located more than one km away. The severity of the 1438–39 outbreak may have called for such unconventional measures. Despite the societal disruption caused by epidemic events, Bruges citizens upheld Catholic burial rites at their city cemeteries, respecting individual internment over mass graves throughout the second plague pandemic.

Cessford et al. (46) have demonstrated how medieval society quickly adapted to the recurrent rhythm of plague outbreaks, with mass graves being the exception rather than the norm for *Y. pestis*-induced mortality. Although mass graves remain valuable sources of information, research needs to be broadened and further incorporate attritional cemeteries, reporting screening results as to fully understand the pathogen landscape of medieval and early modern Europe, social differentiation in disease exposure, and the various social responses to epidemic outbreaks. The non-targeted aDNA screening of parish cemeteries in our study provides first insights for Bruges, one of the most important metropoles of medieval Europe. We extended the genomic record of the second plague pandemic for the first time to Belgium, and by integrating historical evidence with high-resolution radiocarbon dating provide further refinement in the pandemic’s geographical reach and chronology.

## Materials and methods

### Analysis of historical records

The dataset presented in **Fig. 1** and **Dataset S1** contains all deceased citizens (burghers) of illegitimate birth whose estates were assessed by the municipal authorities of Bruges and recorded in the city accounts, preserved either at the City Archives of Bruges (CAB) or at the State Archives of Belgium (ARA) (739 records, 1345–1490). In 1438 the count of Flanders temporarily claimed the right of bastardy as punishment for the Bruges revolt of 1436–38 (74). For 23 February 1438 – 19 September 1445, the estates of deceased ‘bastards’ were accounted for by the *schout* (comital bailiff) of Bruges (Brussels, ARA, Rekenkamers, nrs. 13773–13774). From 1446 onwards no comparable serial records survive; in 1477, the city reclaimed the right of bastardy, and the city-account series resumes in 1477–78. The surviving evidence is discontinuous and contains substantial chronological gaps. To make periods of unequal length comparable, all accounts are expressed as deaths per year. Information on sex (male, female, unknown) and age category (adult, child, unknown) is not explicitly recorded in the sources and has therefore been inferred. Sex was determined on the basis of personal names. Age categories were reconstructed from a combination of indicators, including the use of diminutive name forms (which were interpreted as referring to children*), marital status (e.g. married or widowed individuals were classified as adults), and additional relational information recorded in the sources, such as references to an individual as the son or daughter of another person.

* Note on the use of diminutive name forms as an age indicator: Following the analysis of medieval naming practices by Dupont (75), diminutive forms among men disappear almost completely in the 20–25 age category. Among women, the pattern is more complex: as with men, the proportion of diminutive forms declines with age, but unlike men, approximately 10–20% of women older than twenty-five retained a diminutive form as their given name. Diminutive forms should therefore generally be interpreted as indicating an age below approximately 20–25 years, while allowing for occasional adult female exceptions. In the present dataset, however, this problem is largely absent. In 28 of the 30 female cases with a diminutive name, the record also contains additional relational information such as “daughter of” or “child of”, which independently suggests minority status. Only Grielekin van Oostburg and Lijskin Ghiselins f. Willems lack such supplementary information. Consequently, with the possible exception of these two cases, the individuals classified as Child (C) can reasonably be situated below the age of approximately 20–25 years.

### Individual selection

A total of 50 individuals were selected for aDNA analysis from the two analyzed cemeteries, the Church of St Anne (BRSA, n=16) and Church of Our Lady (BRUG, n=34). The primary selection criterium for the sampled individuals from both cemeteries was their dating in the late-medieval to early modern period. Dates were estimated on the basis of the individuals’ stratigraphic positions, associated artefacts and ways of burial (for example, painted brick tombs, which were characteristic of high-status burials in late-medieval Bruges). Dates were controlled in a second instance by radiocarbon dating. Further criteria aimed at skeletal completeness and preservation, and the presence of teeth as the preferred element for the study of pathogen DNA (76, 77). Selected burials finally needed to reflect the whole social spectrum, encompassing brick tombs, coffin burials, and simple pit graves, and were to be evenly distributed across the entire cemetery.

### Sampling, DNA extraction, library preparation, and shotgun sequencing

Circa 40-50 mg of powder was recovered from the pulp chamber of the sectioned teeth, complemented by the root if necessary (78). DNA was extracted from the powdered material according to a previously established protocol, optimized for the retrieval of short DNA fragments (79). Briefly, tooth powder was incubated during 24 h at 37 °C in 1 mL of DNA lysis buffer containing EDTA (0.5 M, pH 8.0) and proteinase K (0.25 mg ml−1). DNA was bound to silica-magnetic beads, purified with PE buffer, and eluted in 25 µL of Tris– EDTA–Tween (TET) buffer containing 10 mM Tris-HCl, 1 mM EDTA (pH 8.0), and 0.05% Tween-20.

For the BRUG samples, single-stranded, half-UDG treated libraries were prepared from an input DNA extract of 25 μl in the dedicated aDNA facilities of the University of Tübingen, following protocols in Rohland et al. (80) and Gansauge et al. (81). Libraries were diluted to 10 nM and pooled equimolarly, in preparation for sequencing. Positive and negative controls for both DNA extraction and library preparation accompanied all samples throughout the laboratory workflow. Since BRUG004 exhibited low endogenous *Y. pestis* aDNA, additional genomic libraries were prepared from residual DNA extract, resulting in a total of four libraries. For the BRSA samples, double-stranded, non-UDG treated libraries were made in the clean room of the Paleogenomics and Molecular Genetics platform at the National Museum of Natural History in Paris. Established protocols were followed for aDNA extraction (82) and libraries (83). Shotgun sequencing of non-UDG and half-UDG libraries was respectively done on NexstSeq and NovaSeq Illumina platforms, with a target depth of 12 and 60 million reads.

### Metagenomic screening

Following demultiplexing, raw shotgun data were processed with the EAGER pipeline v1.92.56 (84). AdapterRemoval v2.2.0 (85) was used to remove Illumina adaptors (minimum overlap 1 bp) and to filter reads with a minimum base quality of 20 and sequence length >30 bp. All datasets were then screened for microbial DNA using the MALT/HOPS metagenomic pipeline. All pre-processed reads were first subject to taxonomic classification with MALT v0.41.1 (86) against a custom-built database comprising all bacterial taxa available in the NCBI RefSeq database (87) (updated September 2022). MALT was run with the parameters ‘-id 90 -t 32 -m BlastN -at SemiGlobal -top 1 -sup 1 -mq 100 –memoryMode load -ssc -sps’. The resulting alignment files were then input into MALTExtract to qualitatively assess alignments against a predefined list of human-associated pathogens (88). Briefly, MALTExtract assigns confidence levels based on predefined criteria: Step 1 indicates a declining edit-distance distribution of reads aligned to a given taxon; Step 2 indicates the presence of nucleotide substitutions consistent with ancient DNA (aDNA) damage; and Step 3 requires both criteria to be met. Taxa assigned a step classification were subsequently inspected manually in MEGAN v6.24.22 (89) to assess read quality, evenness of coverage, and characteristic aDNA damage patterns. Candidate taxa were further validated by querying aligned reads against the NCBI BLASTN database (90) to confirm taxonomic specificity. Taxa were considered authentic candidates only if they met the MALTExtract criteria, passed manual inspection, and were independently supported by BLASTN-based taxonomic validation.

In addition, to screen for viral aDNA, a separate MALT (86) run was performed against a custom database representative of extant viral diversity (updated September 2022) using the parameters ‘-id 85.0 -v -t 32 -m BlastN -at SemiGlobal -top 1 -sup 1 -mq 100 --memoryMode load -ssc -sps’. Viral alignments were then further examined using MALTExtract (88) with a minimum percentage identity (-minPI) of 80, a top percent value (–top) of 0.05, and default settings for all remaining parameters. Aligned reads were then manually inspected in MEGAN v6.24.22 (89) and evaluated for genomic region complexity, read quality, and taxonomic specificity using NCBI BLASTN (90). Finally, a further MALT run was set up to screen for potential *Plasmodium* detections, replicating the approach used by Michel et al. (91). However, in this case no candidates could be identified. Bacterial and viral taxa that passed all validation criteria described are summarized in **Fig. 3** and **Dataset S2.**

### Yersinia pestis in-solution hybridization capture

*Y. pestis* candidates were subjected to two rounds of targeted enrichment using probe sets described previously (51), based on publicly available modern genomes: the *Y. pestis* CO92 chromosome (NC_003143.1), CO92 plasmid pMT1 (NC_003134.1), CO92 plasmid pCD1 (NC_003131.1), KIM10 chromosome (NC_004088.1), Pestoides F chromosome (NC_009381.1), and the *Y. pseudotuberculosis* IP32953 chromosome (NC_006155.1). In preparation for capture, libraries were amplified with IS5 and IS6 primers to obtain 1–2 μg of input DNA. Amplified libraries were then purified with the MinElute DNA Purification Kit (QIAGEN), eluted in EB buffer containing 0.05% Tween-20 and quantified. The captured samples were then sequenced on a NovaSeq Illumina platform to a target depth of 15 million reads.

### Yersinia pestis genome reconstruction and authentication

The resulting FASTQ files were then processed using EAGER v1.92.56 (84). Following adapter clipping with AdapterRemoval v2.2.0 as described previously (85), terminal nucleotides were removed from half-UDG treated ss-libraries to minimize substitutions arising from aDNA damage. Trimming was performed with fastx_trimmer v0.0.14 from the FASTX-Toolkit (http://hannonlab.cshl.edu/fastx_toolkit/license.html), removing 1 bp from the 5′ end and 2 bp from the 3′ end. Reads were then mapped against the *Y. pestis* CO92 (NC_003143.1) reference genome with the Burrows–Wheeler Aligner (BWA, v0.7.12; 93) according to the parameters: n=0.01 (non-UDG datasets), or n=0.1 (trimmed half-UDG), with seed length disabled (l=9999). SAMtools v1.3 (93) was then used to filter reads with a mapping quality lower than 37 and MarkDuplicates v1.140 was used to remove PCR duplicates. Finally, patterns of aDNA damage were estimated using mapDamage v2.0 (94).

Variant calling was subsequently performed using UnifiedGenotyper of the Genome Analysis Toolkit (GATK) v3.5 (95), applying the parameter ‘EMIT_ALL_SITES’. The resulting SNP profiles for all newly generated genomes were then comparatively analysed with using MultiVCFAnalyzer v0.85.2 (96) against a dataset of 125 modern and 71 second pandemic *Y. pestis* genomes (minimum 4-fold coverage for inclusion; **Dataset S4.3**), with the *Y. pseudotuberculosis* reference IP32953 (NC_006155.1) included as an outgroup. MultiVCFAnalyzer was run using a minimum genotyping score of 30, a minimum coverage of 4, and 90% support for SNP positions. In addition, comparative SNP calling excluded previously defined non-core and repetitive regions, regions containing ribosomal RNA, transfer-messenger RNA, transfer RNA, or insertion sequences (IS), and false-positive SNP positions reported in previous studies (**Dataset S4.6**). The resulting SNP alignment comprised 1,753 positions.

Low-coverage samples BRUG009, BRUG011, and BRUG018 were equally mapped to a concatenated reference, including the CO92 chromosome and the pCD1 (NC_003131.1), pMT1 (NC_003134.1), and pPCP1 (NC_003132.1) plasmids, masking the problematic pPCP1 region between 3,000–4,200 bp (97). Based on the breadth of coverage and reads mapping to all plasmids (especially pPCP1 specific to *Y. pestis*), false positives can be excluded (**Dataset S4.2**).

### Evaluation of singleton SNPs and phylogenetic reconstruction

False SNP calls arising from environmental background DNA in metagenomic datasets have been well documented in previous studies (e.g. 8, 98, 99). To address this issue, singleton SNPs in both newly generated genomes as well as previously published datasets were assessed using the SNP Evaluation tool (https://github.com/andreasKroepelin/SNP_Evaluation).

For UDG-treated datasets, SNP exclusion criteria were based on those described in previous studies (8, 98, 99). A SNP was classified as ‘TRUE’ if: (i) comparison of lenient (BWA mismatch parameter -n 0.01) and strict (-n 0.1) mapping resulted in a coverage increase of less than 10%, (ii) no heterozygous SNP positions, and (iii) no gaps in genomic coverage observed within the evaluated region.

For non-UDG-treated datasets, singleton SNPs were assessed within a 50-bp window using lenient mapping parameters only (-n 0.01), followed by base quality rescaling with mapDamage v2.0 (94). SNPs were classified as ‘TRUE’ if (i) any heterozygous SNP positions within the evaluated region were consistent with aDNA damage (C-to-T or G-to-A substitutions) and (ii) no gaps in genomic coverage were observed. The DeDamagevcf.R script published by Valtueña et al. (99) was used to mask substitutions potentially attributable to DNA damage in non-UDG VCF files. Unmodified VCF files were retained for counting positions with no coverage.

SNPs meeting these criteria were subjected to further scrutiny through manual inspection in Integrative Genomics Viewer (IGV; 100). SNPs were classified as ‘FALSE’ if (i) a BLASTN search of sequences supporting the SNP call revealed similarity to reference sequences other than *Y. pestis* or *Y. pseudotuberculosis*, (ii) supporting reads contained more than two substitutions, or (iii) the SNP was supported by fewer than 10 reads and the position was heterozygous (**Dataset S4.5**).

MultiVCFAnalyzer was subsequently rerun using the updated exclusion regions (**Dataset S4.4**). A 90% partial-deletion threshold was then applied to the resulting SNP alignment in Molecular Evolutionary Genetics Analysis (MEGA v11; 101), retaining 1,504 positions. A maximum-likelihood (ML) phylogenetic tree was inferred using IQ-TREE 2 (102), using ModelFinder to identify TVMe+FQ as the best supported substitution model and 1,000 bootstrap replicates. The resulting tree was visualized using the R package ggtree (103; **Fig. 4** and **SI Appendix S3.1**).

### Estimated phylogenetic placement of low-coverage genomes

To establish a robust reference phylogeny for the placement of low-coverage genomes, only genomes with greater than 10x coverage and at least 80% of the genome covered at ≥4x were included. MultiVCFAnalyzer was used to generate a multiple-sequence alignment, as described above, which was subsequently converted to VCF format using SNP-sites (104). A maximum-likelihood (ML) phylogenetic tree was inferred using RAxML-NG (105) with the GTR+G substitution model, 10 parsimony-based starting trees (--tree pars{10}), 200 bootstrap replicates (--bs-trees 200), and *Y. pseudotuberculosis* IP32953 as the outgroup (--outgroup Ypseudo-IP32953). The resulting reference phylogeny was then used with pathPhynder (58) to assess coverage of phylogenetically informative SNPs and thereby evaluate supported placement of four low-coverage genomes (BRSA006, BRUG009, BRUG011, and BRUG018). Results are summarized in **SI Appendix S3.3**.

### Human DNA analysis

Genetic sex was determined on the basis of X- and Y-chromosome coverages, divided by the autosomal coverage (106). Haplogroups of BRSA006, BRSA007, and BRSA008 were identified using Haplogrep 3 (107) after calling a mitochondrial consensus using schmutzi (108).

## Acknowledgements

We are grateful to Dorothée Drucker, Kristof Haneca, Nele Vanholme, Charlotte Verhaeghe, Sophie Barbaix, Cosima Müller-Sussi, the Paleogenomics and Human Genetics Platform at the National Museum of Natural History in Paris, the IGenSeq Sequencing Platform, Raakvlak, and the City of Bruges for their help in this study.

## Data availability

FASTQ files of *Y. pestis*-positives will be uploaded to the European Nucleotide Archive upon publication of this paper.

Custom-built databases of bacterial taxa, viral diversity, and *Plasmodium* detection will be uploaded to GitHub upon publication of this paper.

## Supplementary files

SI Appendix 1: Osteological biographies of individuals with detectable Y. pestis.

SI Appendix 2: Explanatory note on radiocarbon dating and dating effects.

SI Appendix S3: Expanded maximum-likelihood phylogenetic tree of second plague pandemic and modern *Y. pestis genomes* (≥4X coverage) with bootstrap values (S3.1), pairwise SNP distance plot for genomes on the 1A, 1A2, and 1B branches (S3.2), and pathPhynder placement for BRSA006, BRUG009, and BRUG011 (S3.3).

Dataset S1: Mortality of citizens (burghers) of illegitimate birth subject to municipal estate assessment in Bruges (1345-1490). Individual records in city (S1.1) and *schout* (S1.2) accounts, deaths per accounting period and annualized rates (S1.3), aggregated *schout* accounts (S1.4), and periods without data (S1.5).

Dataset S2: HOPS output after manual evaluation with the number of reads assigned to putative pathogens.

Dataset S3: Demographic data, radiocarbon dates, and dietary isotope values for individuals with confirmed *Y. pestis* infection.

Dataset S4: Summary statistics of the EAGER output for the captured samples mapped to the NC_003143.1 reference (*Yersinia pestis* CO92, complete sequence) (S4.1). Coverage of captured samples mapped to a concatenated *Y. pestis* reference, including the complete sequences of the chromosome and the pCD1, pMT1, and pPCP1 plasmids (NC_003143.1, NC_003131.1, NC_003134.1, NC_003132.1) (S4.2). Ancient and modern genomes used in the phylogenetic tree (S4.3). SNP table used to build the phylogenetic tree (S4.4). SNPs flagged through SNP Evaluation and associated statistics (S4.5). List of SNPs excluded from phylogenetic analysis (S4.6).

