## Supplementary material for "Bruges-la-Morte: The second plague pandemic in a medieval metropolis": SI Appendix 1

**SI Appendix 1: Osteological biographies of individuals with detectable *Y. pestis.***

**Bruges – Church of Our Lady**

*BRUG004 (archaeological ID: IND532; GR794)*

BRUG004 was the first of two buried individuals in a 14^th^-century painted burial tomb (archaeological feature S13064) (**Fig. S1**). The tomb was made of red brick and plastered on the inside. Both individuals were laid on top of each other, each in their own coffin. BRUG004 was laid on the back, in an extended position. Both arms were disturbed, possibly due to the later entombment of the second individual. These tombs were only built for the upper class of their time, suggesting BRUG004 had a high socio-economic status.

The skeleton is less well preserved but almost complete. Based on morphological and metric traits this individual is male (1-3). Skeletal fusion suggests an age at death of 17-20 years old (4-6). Estimation of stature resulted in a length of 170.1 cm (3.27 cm s.d.) (7).

Multiple non-metric traits are observed: interruption groove at the upper incisors, dental tuberculum at the upper left canine, unilateral clavicle foramen on the right, split spinous processes of the third, fourth and fifth cervical vertebrae, double foramen at the fourth and fifth cervical vertebrae and bilateral elongated patellae. Both humeri present a sulcus at the insertion of the latissimus dorsi and deltoid tendons.

Moderate calculus deposits are present on most teeth. Two periapical abscesses are present at the roots of first upper molars, following heavy occlusal and interproximal crown decay or caries of upper and lower molars (8).

The fourth lumbar vertebra presents a lytic lesion at the anterior inner margin of the body, protruding the proximal endplate. Minimal new bone formation suggests rapid destruction, possibly due to an abscess following local infection or trauma. The neighbouring third lumbar vertebra was not affected.

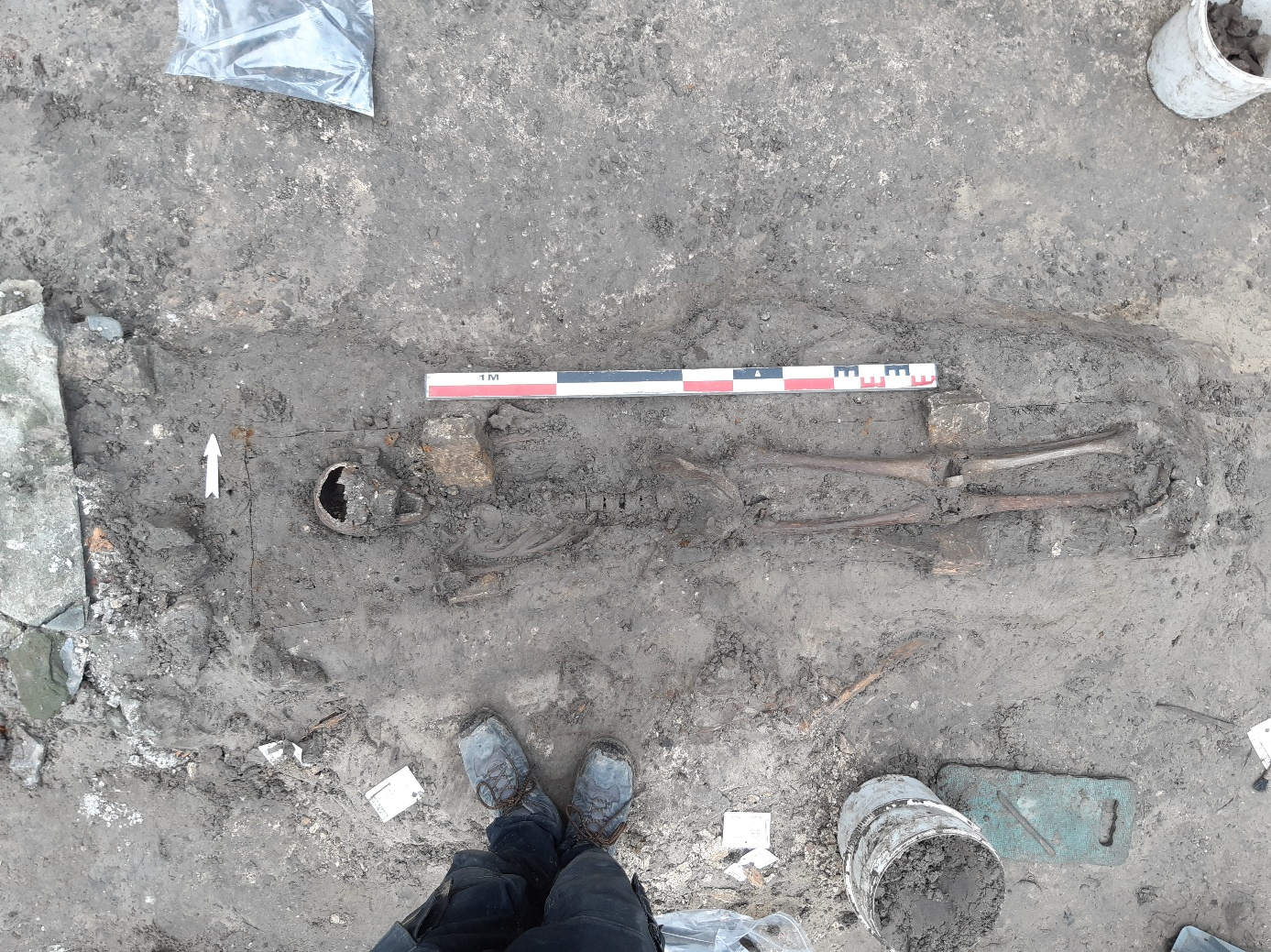

**Figure S1**: Individual BRUG004. Photo: BAAC Vlaanderen.

*BRUG009 (archaeological ID: IND 75; GR111)*

BRUG009 was buried on the back in an extended position (**Fig. S2**). The upper body was disturbed by nearby graves. A dark grey discoloration in the ground and iron nails indicate the use of a wooden coffin.

The skeleton was less well preserved and due to postmortem disturbance only 50-75% complete. Dental eruption and skeletal fusion indicate an age at death of around 14 years old (4-6). Sex and stature estimation was not possible due to the developmental age of the individual.

Most upper teeth were lost postmortem but the lower second incisors, left canine, second premolars and second molars show slight signs of linear enamel hypoplasia, indicating physiological stress or disease during childhood, around the age of 2-9 years (8). In addition, signs of cribra orbitalia, abnormal porosity of the eye sockets, also indicate the presence of physiological stress, possibly due to metabolic deficiency, infection or genetic disease (9).

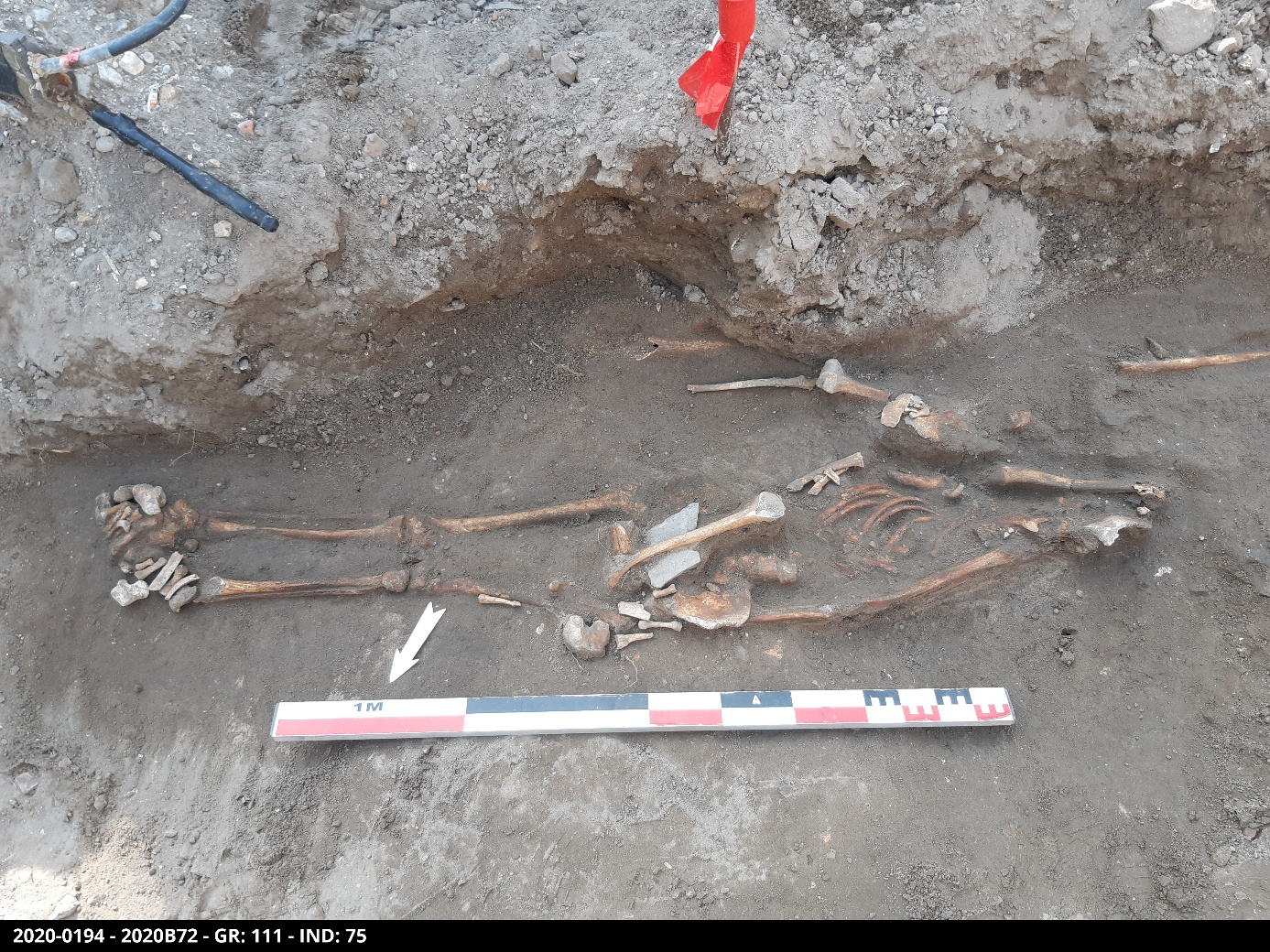

**Figure S2**: Individual BRUG009. Photo: BAAC Vlaanderen.

*BRUG011 (archaeological ID: IND124; GR167)*

BRUG011 was buried on the back, arms crossed in a 90° degree angle around the body and legs extended (**Fig. S3**). Nails indicate the use of a wooden coffin.

The skeleton is well preserved and almost complete. Based on morphological and metric traits, this individual is female (1-2). Degeneration of the pubic symphysis and sternal ends indicate an age at death of 50+ years (10-12). Estimation of stature resulted in a length of 152.41 cm (3.72 cm s.d.) (7).

Several non-metric traits are present: split spinous processes of the third, fourth and fifth cervical vertebrae, double foramen in the fifth and sixth cervical vertebrae, bilateral vastus notches and squatting facets. These features are not uncommon and possibly genetically induced. Squatting facets are often linked to prolonged and frequently squatting or kneeling.

Entheseal changes are adaptations along the enthesis, attachments of tendons and ligaments to the bone. They often occur due to biomechanical stress and may contribute to the study of past activities, but these markers are also influenced by age, sex and underlying disease (13). This individual presented several entheseal changes, which are not uncommon among older individuals: bilateral ossification of deltoid and trapezoid insertion of the clavicles, radial tuberosities, collateral ligaments of the hand phalanges, lesser trochanters, bilateral patellar tufting and slight bilateral calcaneal spurring.

Thirteen teeth were lost antemortem, which is more common among old individuals. The alveolar sockets were completely closed. Hypercementosis is present on the roots of the upper molars, indicating stress or trauma. This could be linked to a periodontal abscess at the right upper first molar. Two periapical abscesses are present at the roots of right upper and lower canines. Moderate calculus deposits are present on upper molars and lower incisors (8).

Well organised endocranial new bone formation at the frontal bone suggest a former healed infection or inflammation of the meninges. Degenerative changes were located in several joints. Osteoarthrosis could be determined at both shoulder joints, most costotransverse joints, low thoracic articulation joints and right hip joint. Degenerative disc disease occurred at the cervical and upper thoracic vertebrae. These degenerative changes are not uncommon amongst old individuals (14).

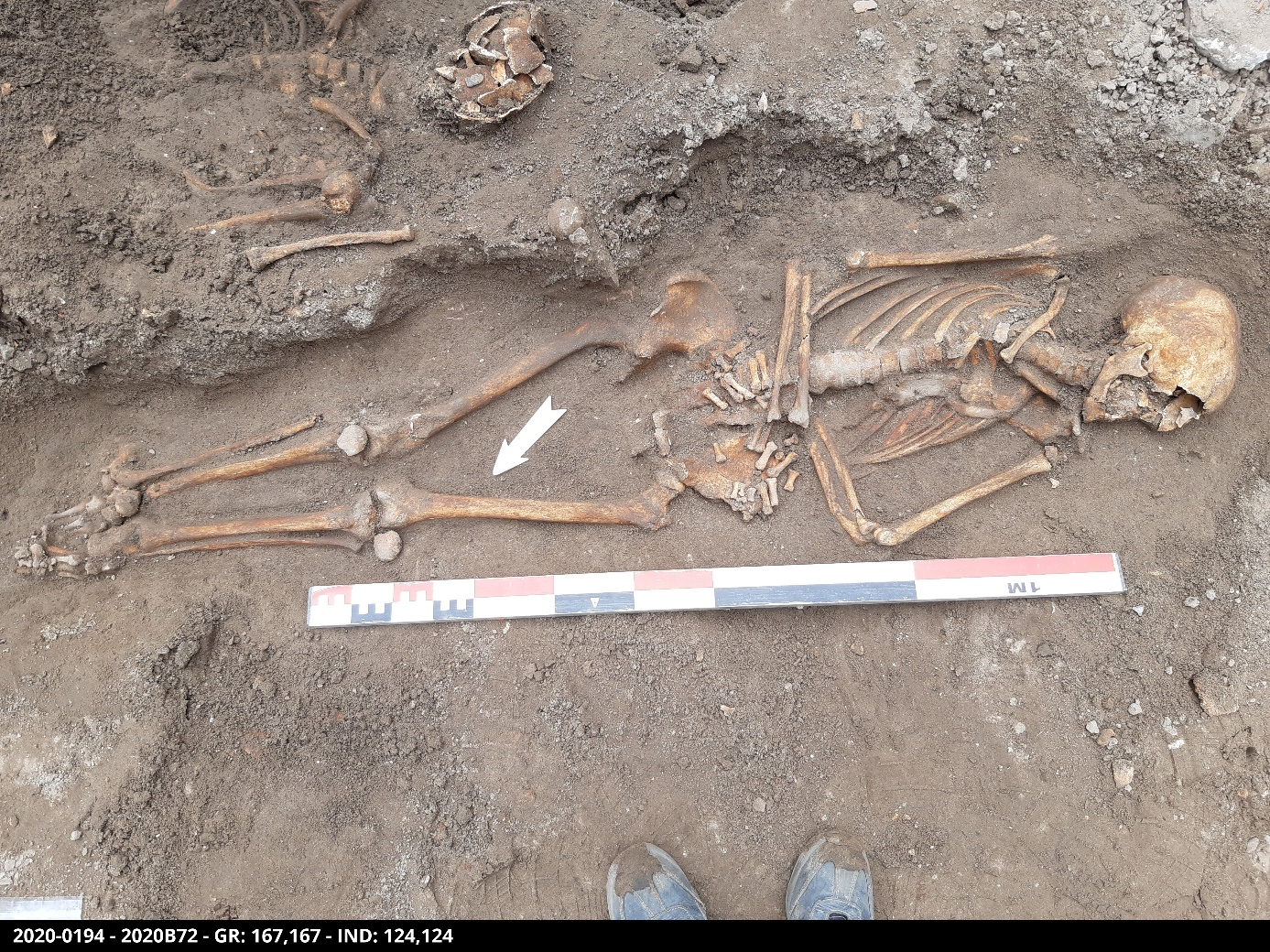
 **Figure S3**: Individual BRUG011. Photo: BAAC Vlaanderen.

*BRUG018 (archaeological ID: IND428; GR626)*

BRUG018 was buried on the back in an extended position, both arms flanking the body (**Fig. S4**). The use of a wooden coffin could be derived from a dark grey rectangular discoloration in the ground and iron nails around the skeleton.

The bones are very well preserved and the skeleton is more than 75% complete. Based on skeletal fusion and dental eruption, BRUG018 is an adolescent of 11-14 years old (4-6, 15). Biological sex markers are not yet present at this age.

Several non-metric traits were present: interruption grooves at the upper second incisors, late presence of the metopic suture or non-union of the frontal bone, bilateral symphalangism or fusion of the middle and distal phalanges of the fifth toe.

Slight linear enamel hypoplasia on the canines, premolars and second molars indicate physiological stress or disease during childhood, likely around 3-9 years old. Moderate calculus deposits are present on most teeth. Occlusal chipping of the upper right first incisor may indicate the use of teeth as a tool or ‘third hand’ (8).

Slight porosity with white discoloration on the vascular side of a left rib shaft may indicate the presence of a respiratory infection. Metaphyseal flaring and abnormal porosity of the distal humeri, ulnae, left radius and femora suggest a metabolic disease, presumably rickets, the result of a chronic vitamin-D deficiency during childhood due to a lack of intake (via nutrition or sun exposure) or a genetic defect (9).

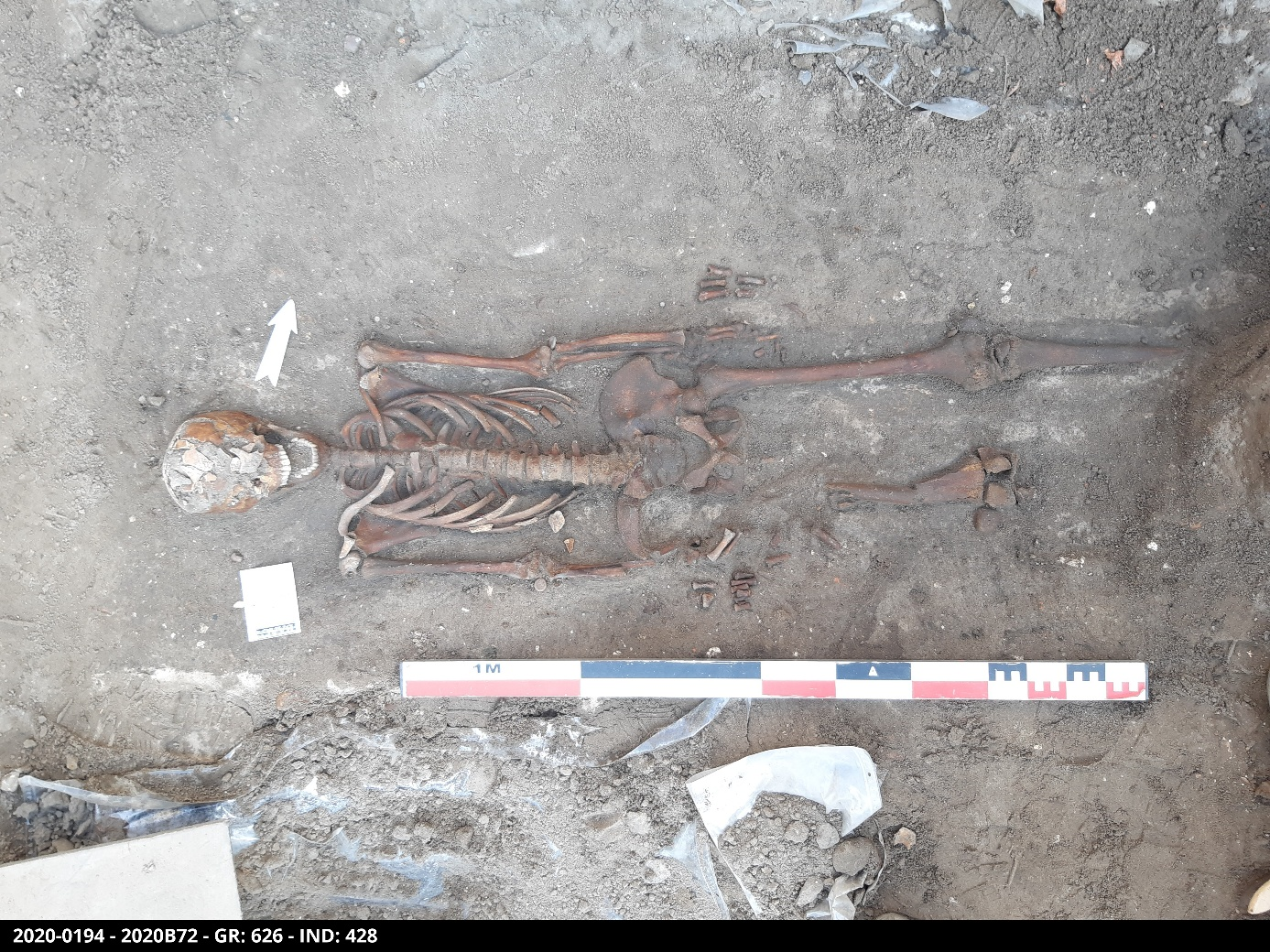

**Figure S4**: Individual BRUG018. Photo: BAAC Vlaanderen.

*BRUG026 (archaeological ID: IND690; GR1043)*

BRUG026 was buried on the back in an extended position with crossed arms on the abdomen (**Fig. S5**). There were no clear signs of a coffin, but the flattening of the ribs and shoulders may indicate a hollow space around the body, as can result of the use of a coffin. A copper stain or green discoloration on the right femoral neck suggests the presence of a metal object. This object could not be determined. A piece of reshaped animal bone, presumably the piece of a comb made out of deer, was retrieved above the chest area. This object was possibly gifted to the deceased during their burial.

The skeleton is almost complete, very well preserved and with no fracturing of the individual bones. Based on morphological and metric traits, this individual is male (1-3). Degeneration of the auricular surface and sternal ends indicate an age at death of 36-50 years old (10-12). Estimation of stature resulted in a length of 177,7 cm (2,99 cm s.d.) (7).

Multiple non-metric traits are present: supraorbital foramen, parietal foramen, bilateral double calcaneal facets, symphalangism of the left middle and distal phalanges of the fifth toe and unilateral os acromion or non-union of the acromion to the scapula. The latter trait is often correlated with (repetitively) pulling the shoulder backwards, for example during archery or rowing a boat.

Slight ossification of ligaments are observed in both clavicles, at the insertion of the costoclavicular ligament (bilateral but more pronounced on the left side), the thoracic vertebrae, of the ligament flavum and at the spinous processes, at the lesser trochanter of both femora, at the insertion of soleus on both tibiae and on the posterior calcaneae, the insertion of the Achilles tendon.

Moderate calculus deposits are present on the lower canines and incisors. Slight linear enamel hypoplasia on al canines and incisors indicate physiological stress or disease during childhood, likely around 2-6.5 years old. Occlusal chipping of the upper right first incisor may indicate the use of teeth as a tool or ‘third hand’.

A button osteoma, 17.9 mm in diameter, is located on the left side of the frontal bone. This type of osteoma is primary benign and the reason for their occurrence is often unknown (16). Degenerative changes are presented in the atlantoaxial joint and most costotransverse joints. Osteoarthrosis could be determined in the right knee. Hypervascularisation of the right zygomatic, plus well marked lytic lesions in the lower thoracic and lumbar vertebrae bodies may indicate the presence of tuberculosis (17).

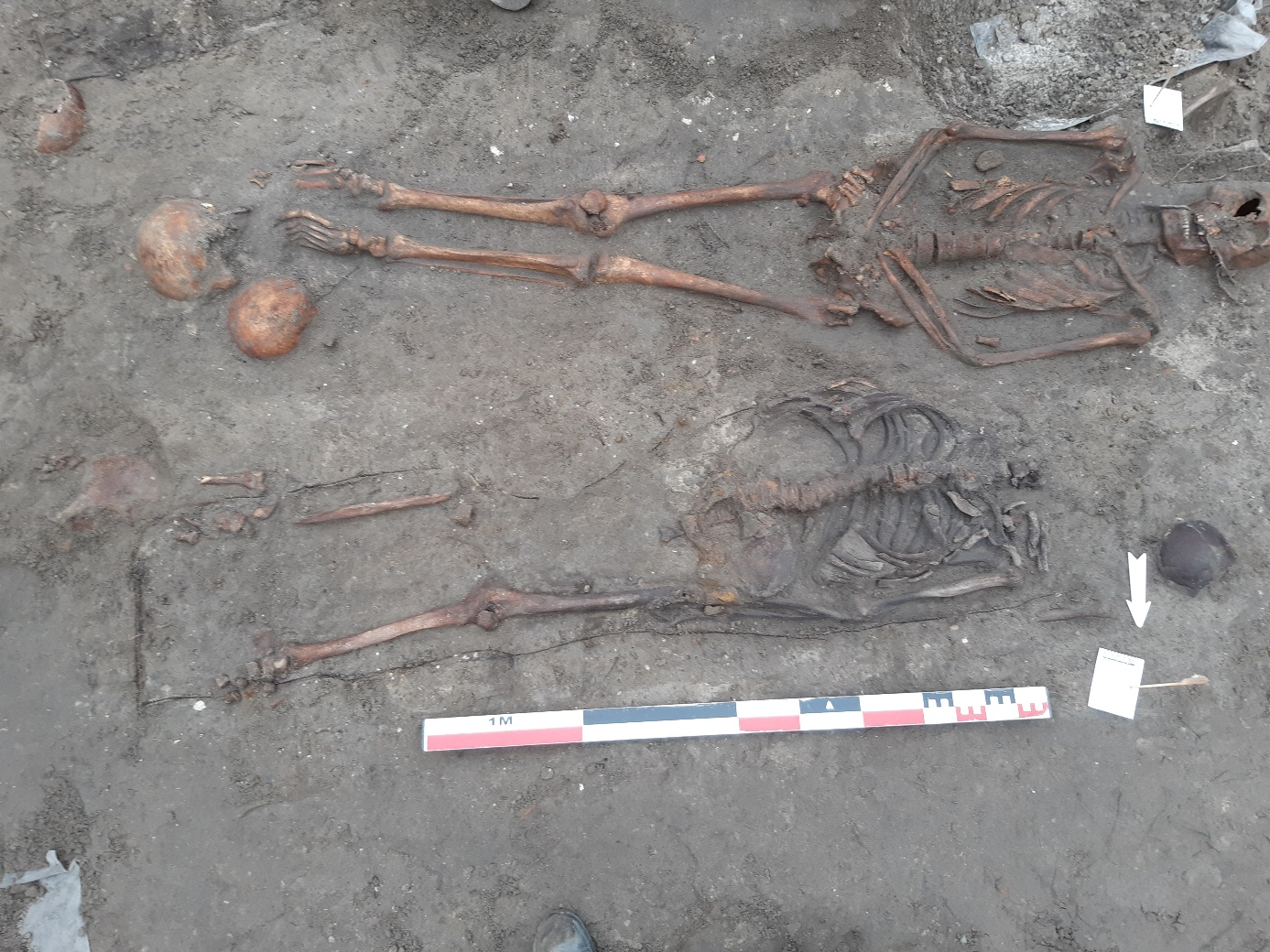

**Figure S5**: Individual BRUG026. Photo: BAAC Vlaanderen.

**Bruges – Church of Saint Anne**

*BRSA006 (archaeological ID: I317; S300)*

The remains of BRSA006 were almost complete (85-90%) and had a good preservation, meaning that the bone surface had no or minimal erosion and fragmentation was limited (**Fig. S6**). Green discoloration due to contact with copper was present on the mandible, left humerus, right ulna, left radius and left tibia.

Osteological analysis identified BRSA006 as a subadult. Developmental changes revealed that the individual was approximately 10-12 years old at the time of death (18-19). Sex and stature were not determined due to the subadult status. A number of non-metric traits were present. Wormian bones or bony islands in the cranial sutures were observed in the right lambdoid suture. Bilateral cortical defects were present at the sternal ends of the clavicles, corresponding to the attachment sites of the costoclavicular ligaments, which connect the clavicles to the first ribs. These defects represent rhomboid fossae, a normal anatomical variant (20). A hypotrochanteric fossa or depression at the posterior side of the proximal femur, where the gluteus maximus muscle inserts, was also visible on both sides.

Pathological conditions that affect the dentition and skeleton were also found. The congenital condition spina bifida or cleft spine was observed in the sacrum. It is a malformation that is most often present in sacral and lumbar vertebrae and consists of incompletely fused neural arches (21-22). Given the relatively limited extent of the observed defect, which may not have caused any adverse health issues, it may be more appropriately classified as an anatomical variant rather than a true pathological condition (23). Infection or inflammation was present on the left side of the mandible. Periosteal new bone was formed, the bone appeared thicker and a lytic lesion was present. Whether the lesion served as a drain for pus during infection of the medullary cavity (osteomyelitis) (22, 24) or as a drainage channel for the abscess associated with the adjacent first molar remains unclear (25). Dental pathologies were present in the form of dental caries and calculus. Slight calculus deposits were present on 13 out of 20 teeth, while moderate deposition was recorded on five. The degree of carious destruction was assessed as moderate in one tooth and extensive in two others. Alveolar bone changes around the lower left first molar indicate that an abscess was present (25).

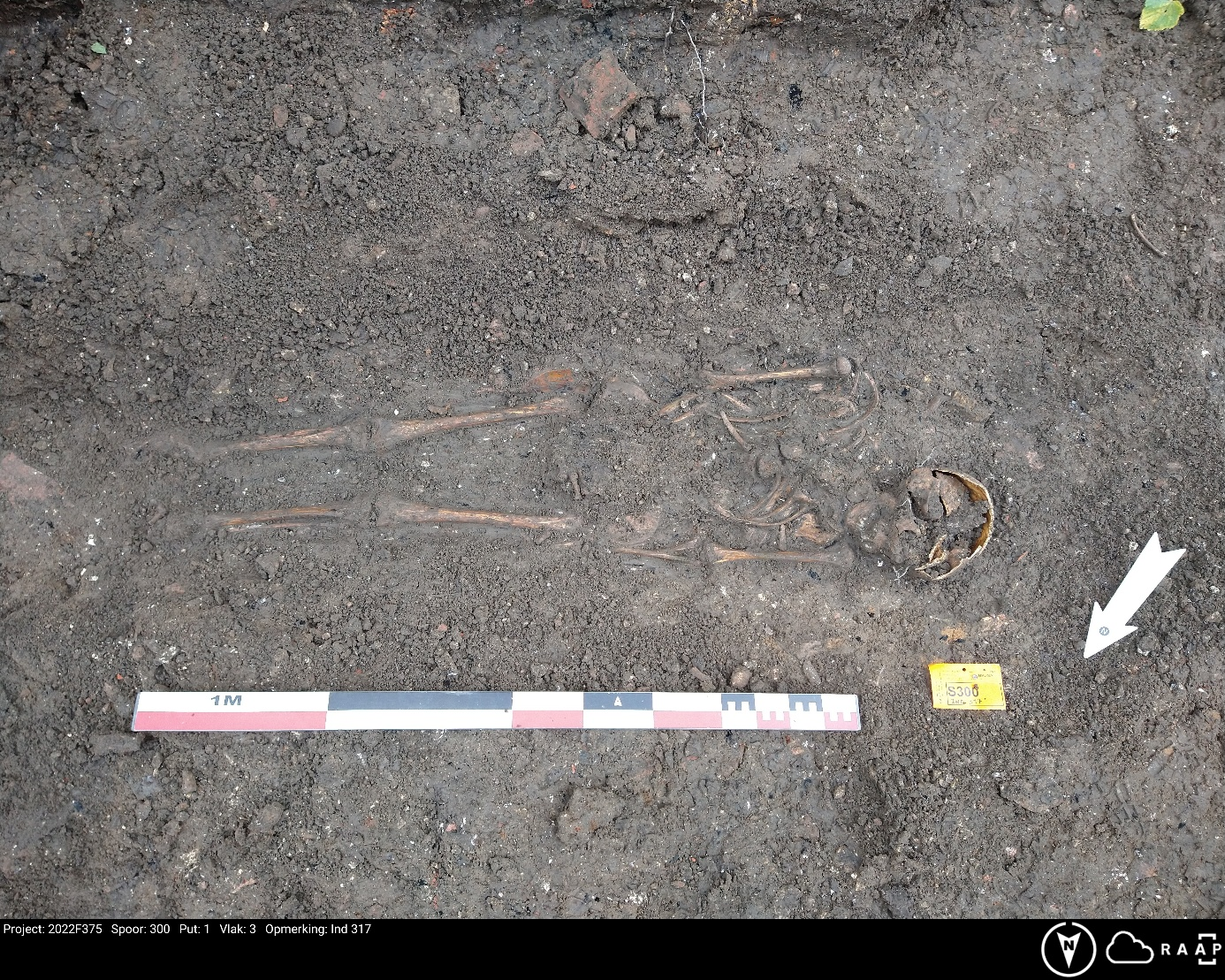
 **Figure S6**: Individual BRSA006. Photo: RAAP België.

*BRSA007 (archaeological ID: I323; S308)*

BRSA007 was 70-75% complete and bone preservation was classed as moderate, reflecting the presence of some erosion of the cortical bone (**Fig. S7**). Most parts of the skeleton were broken in two to three pieces. Examination of sexually dimorphic features of the cranium and pelvis did not allow reliable sex estimation (1-3). Analysis of age-related degenerative changes to the auricular surface and pubic symphysis of the ilium indicated that BRSA007 was aged 30-35 years at the time of death (10, 26-27). Stature estimation could not be performed due to the fragmented condition of the long bones, which precluded the acquisition of reliable osteometric data.

Several non-metric traits were observed. Wormian bones were present within the left and right lambdoid sutures, while a torus palatinus or bony elevation was observed along the median palatine suture of the hard palate. Variations in the cranial foramina included bilateral mastoid foramina, together with a parietal foramen and posterior condylar canal on the left side. The atlas (C1 vertebra) exhibited bilateral posterior bridging, resulting in the formation of arcuate foramina. These osseous bridges, located along the posterior arch of the vertebra, are formed by ossification of the posterior atlanto-occipital membrane over the sulcus arteriae vertebralis. The presence of this variant has been associated with altered blood flow or compression of the vertebral artery in clinical research. Symptoms include headaches, vertigo, dizziness and neck or shoulder pain (28). In addition, a septal aperture or defect in the bony septum between the coronoid and olecranon fossae was present on the distal end of the left humerus.

Analysis of the remains also revealed pathological changes to the bones and dentition. Degenerative joint disease is the deterioration of the joints due to ageing or excessive strain. It is characterised by the presence of osteophytes around joint margins and porosity and subchondral cysts on the joint surface (22, 24). In BRSA007, this condition was observed in the right elbow joint, where marginal osteophytes were present on the distal humerus. The vertebral bodies of third-ninth thoracic vertebrae displayed small, spurred osteophytes along the margins. This is referred to as spondylosis (21-22) and was present in a mild form. On the inferior surface of the twelfth thoracic vertebrae a small indentation or Schmorl’s node was observed. This defect was caused by the herniation of the intervertebral disc, which is often the result of excessive strain (29). Dental pathologies were present in the form of ante-mortem tooth loss and calculus. A total of 24 out of 32 teeth were lost before death, as indicated by the complete resorption of the corresponding alveolar bone (25). Of the remaining teeth, four displayed a small amount of calculus, one displayed moderate calculus deposition and one exhibited excessive calculus accumulation.

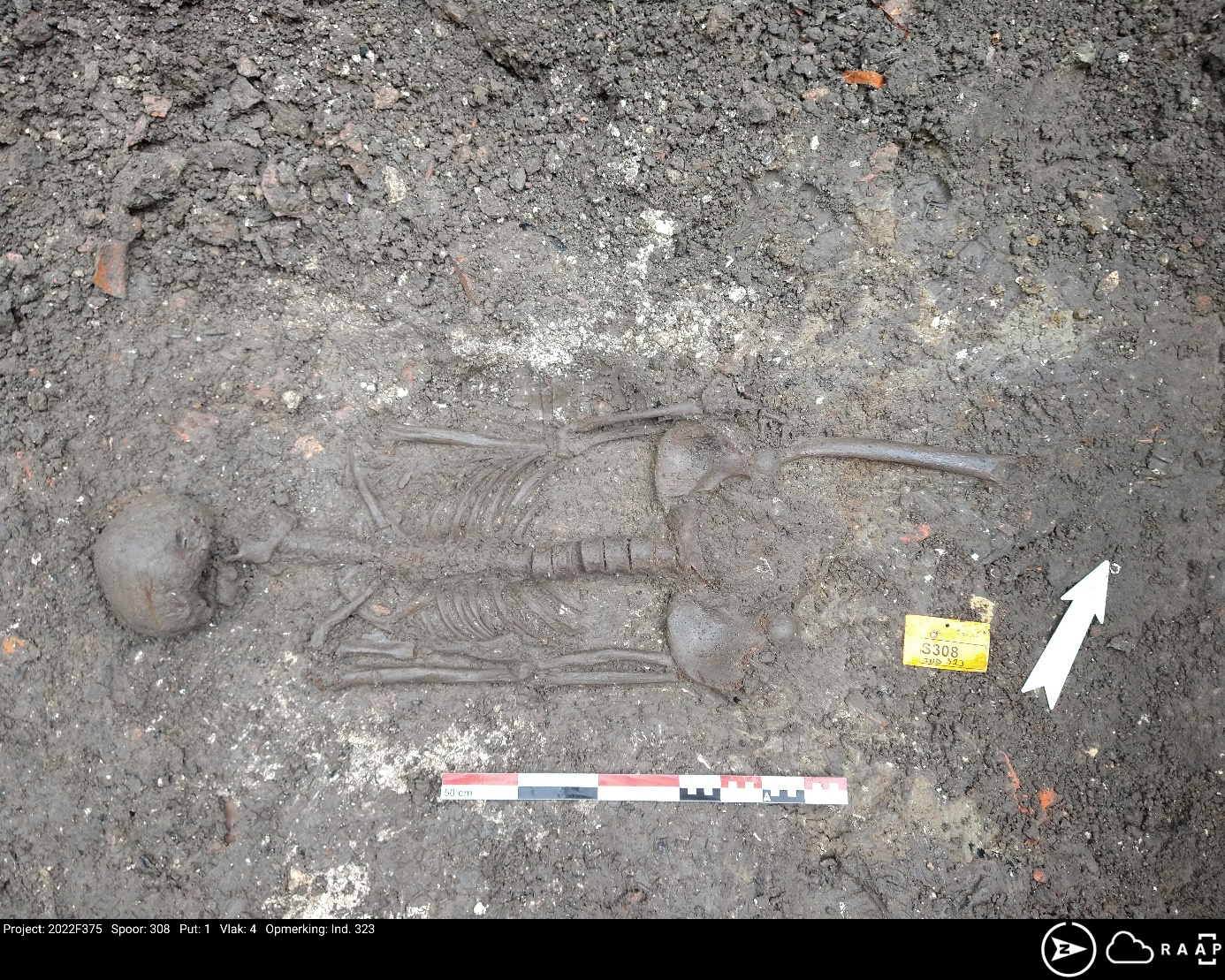
 **Figure S7**: Individual BRSA007. Photo: RAAP België.

*BRSA008 (archaeological ID: I327; S311)*

BRSA008 was 85-90% complete and bone preservation was classed as moderate, indicating the presence of some cortical erosion (**Fig. S8**). The amount of fragmentation of the bones was limited. Osteological analysis identified BRSA008 as a subadult aged approximately 9-11 years old at the time of death, based on dental and skeletal developmental indicators (18-19). Sex and stature estimation were not attempted due to the subadult status of the individual.

A number of non-metric traits were observed. Bilateral wormian bones were present within the lambdoid suture, while a mastoid and a parietal foramen were observed on the left side only. A hypotrochanteric fossa or depression at the posterior side of the proximal femur, where the gluteus maximus muscle inserts, was only present on the left side. Lastly a double or split articular facet was observed on the right calcaneus.

Dental pathologies were present, including enamel hypoplasia, a non-specific indicator of physiological stress (25). Slight calculus deposits were observed on six out of 19 teeth, while moderate enamel hypoplasia was recorded on four. Physiological stress during childhood can disrupt amelogenesis, which results in pits or bands of deficient enamel (25).

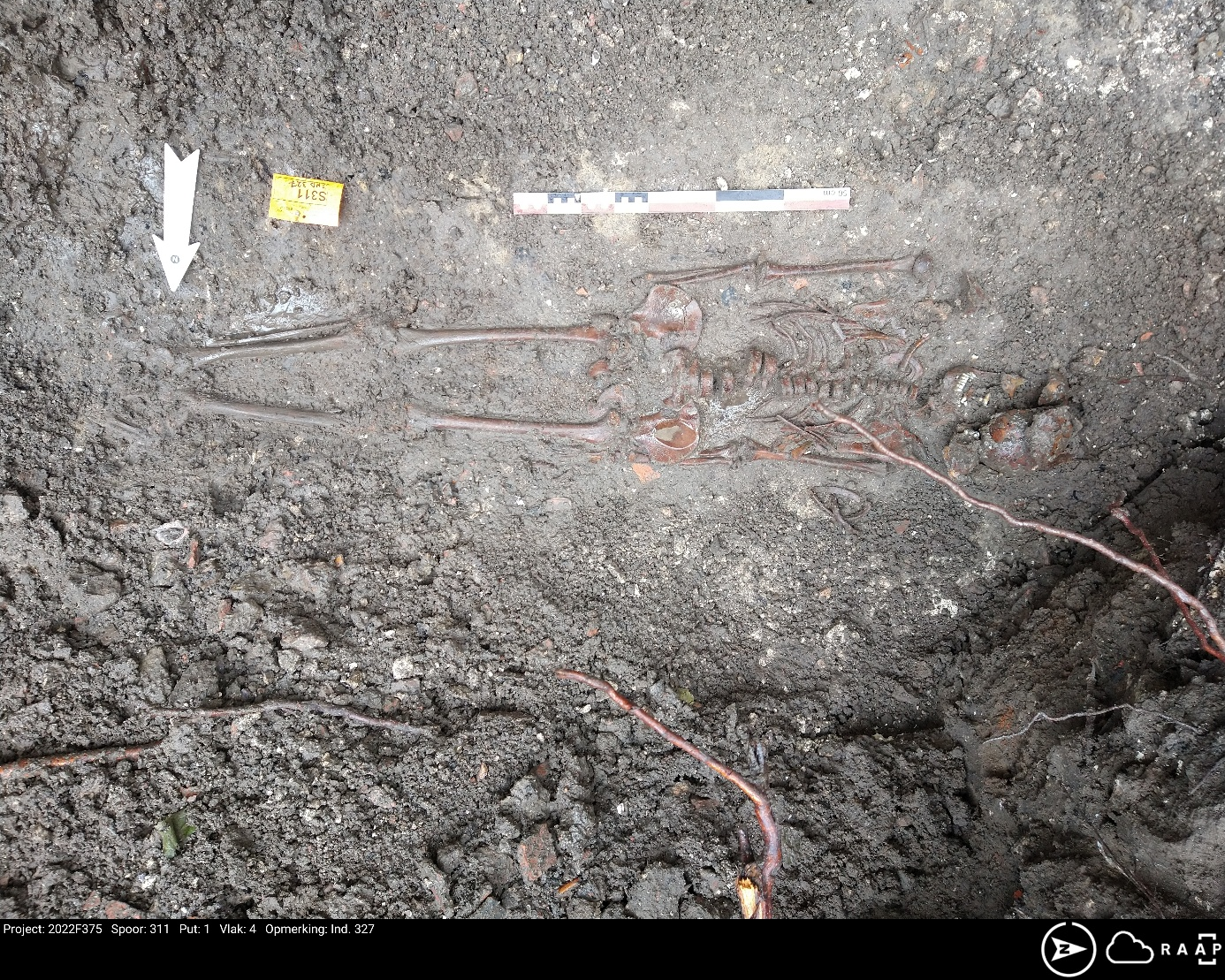
 **Figure S8**: Individual BRSA008. Photo: RAAP België.

*BRSA015 (archaeological ID: I575; S788)*

BRSA015 was 65-75% complete and bone preservation was classed as moderate, indicating some erosion of the cortical bone (**Fig. S9**). Most bones were broken in two to three pieces. Assessment of sexually dimorphic features of the cranium and pelvis suggested that the individual was likely female (1-3). Based on developmental changes, the age at the time of death was 16-22 years (4, 6). Stature estimation could not be performed due to the fragmented condition of the long bones, which precluded the acquisition of reliable osteometric data.

Multiple non-metric traits were identified. Bilateral wormian bones were present within the lambdoid suture, while a posterior condylar canal was visible on the right side only. A septal aperture or defect in the septum between the coronoid and olecranon fossae was observed on the distal end of the right humerus.

Pathological changes were only present on the dentition. Out of 32 teeth, one was lost antemortem due to unknown causes and three were congenitally absent. Small carious lesions were present on three teeth, whereas moderate carious destruction and gross carious lesions were present on two teeth each. Slight calculus deposits were observed on 12 teeth. The alveoli of 21 teeth could be assessed, two of which exhibited periapical (lytic) lesions caused by an abscess or cyst (25). Lastly, slight enamel hypoplasia observed on 16 teeth suggests episodes of physiological stress during childhood (25).

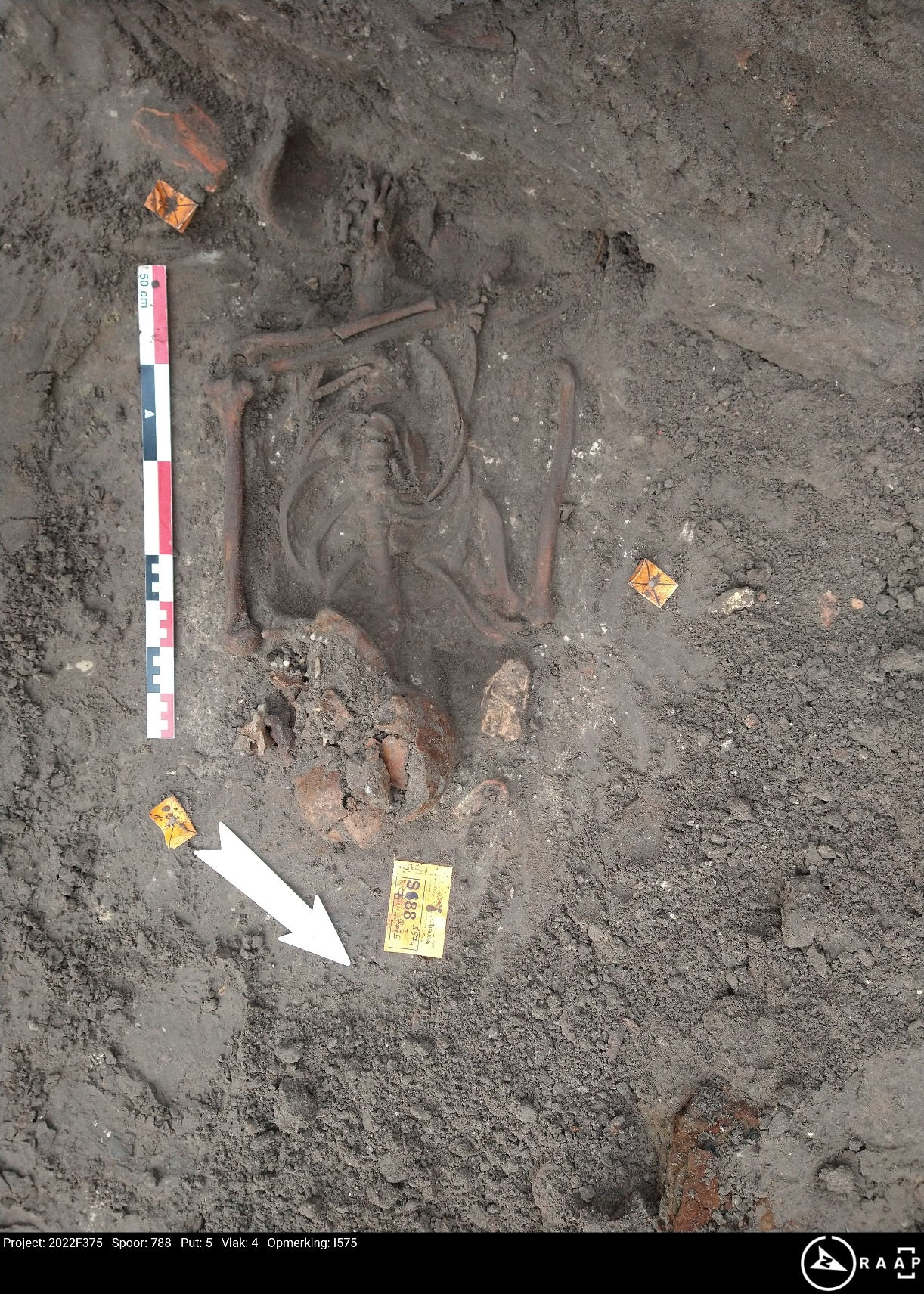
 **Figure S9**: Individual BRSA015. Photo: RAAP België.
