## Supplementary material for "Bruges-la-Morte: The second plague pandemic in a medieval metropolis": SI Appendix 2

**SI Appendix 2: Explanatory note on radiocarbon dating and dating effects.**

Every *Y. pestis*-positive individual has been radiocarbon dated (**Dataset S3**). Radiocarbon dating was initially performed at the Royal Institute for Cultural Heritage, Brussels (RICH). Since the dates of BRSA006, BRSA007 and BRSA008 were remarkable old – predating the construction of a church at that location – controls for BRSA007 (with the highest aDNA coverage) were sent to another laboratory, the Curt-Engelhorn-Zentrum Archäometrie Mannheim AMS facility (MAMS), to identify potential errors introduced by bone preservation, environmental contamination or differences in sample pretreatment. Here, two independent dates were performed, with one repeat from the same collagen, producing comparatively similar results, again placing BRSA007 in the mid- to second half of the 15^th^ century.

It is know that several factors can influence radiocarbon dates, making individuals seemingly older than they truly are. This comprises marine (1) and freshwater (2) reservoir effects, introducing old or depleted carbon with fish consumption, and the human bone collagen offset (HBCO), with collagen not reflecting the moment of death but rather an average of bone (re)modeling (3). To evaluate potential fish intake, dietary isotope analyses were equally performed at RICH and MAMS, with values reported in **Dataset S3**. Radiocarbon and isotope results were then crosschecked with evidence from the phylogeny and archaeological information (stratigraphy, associated material culture and diagnostic ways of burial).

Six individuals, BRUG004, BRUG009, BRUG001, BRUG018, BRUG026 and BRSA007, have heightened δ^15^N values compared to the average for Flanders (11.1±1.3‰)(4), indicating a comparatively higher trophic level in their diet. Previous research has observed that there generally is no meaningful impact of freshwater fish consumption for the region and period in non-clerical contexts and individuals (4). Only for BRUG004, also the δ^13^C value is more enriched than average (-19.8±0.6‰)(4), which could hint at a potential higher intake of marine products for this individual. Nonetheless, bias arising from possible reservoir effects demonstratively falls within the uncertainty range of the radiocarbon dates. The radiocarbon dating of BRUG004 is concurrent with the stylistic dating of the painted tomb in which the individual is buried and its *pestis secunda* genome corroborates this dating.

Other individuals (BRSA006, BRSA007, BRSA008) display different isotopic signatures but yield broadly comparable radiocarbon ages. Phylogenetic analysis demonstrates that these latter burials belong to a common epidemiological context and therefore supports their contemporaneity. BRSA006 and BRSA008 are respectively 10-12 and 9-11 years old (**SI Appendix 1**). The HBCO then is negligible as these children were in a state of skeletal growth and rapid bone turnover.

Taken together, these observations suggest that any potential reservoir or HBCO effects are unlikely to have introduced substantial chronological bias beyond the uncertainty interval of the radiocarbon dates themselves. No offsets were therefore applied.
