## Supplementary figures and images for "Bruges-la-Morte: The second plague pandemic in a medieval metropolis"

### SI Appendix 3.1

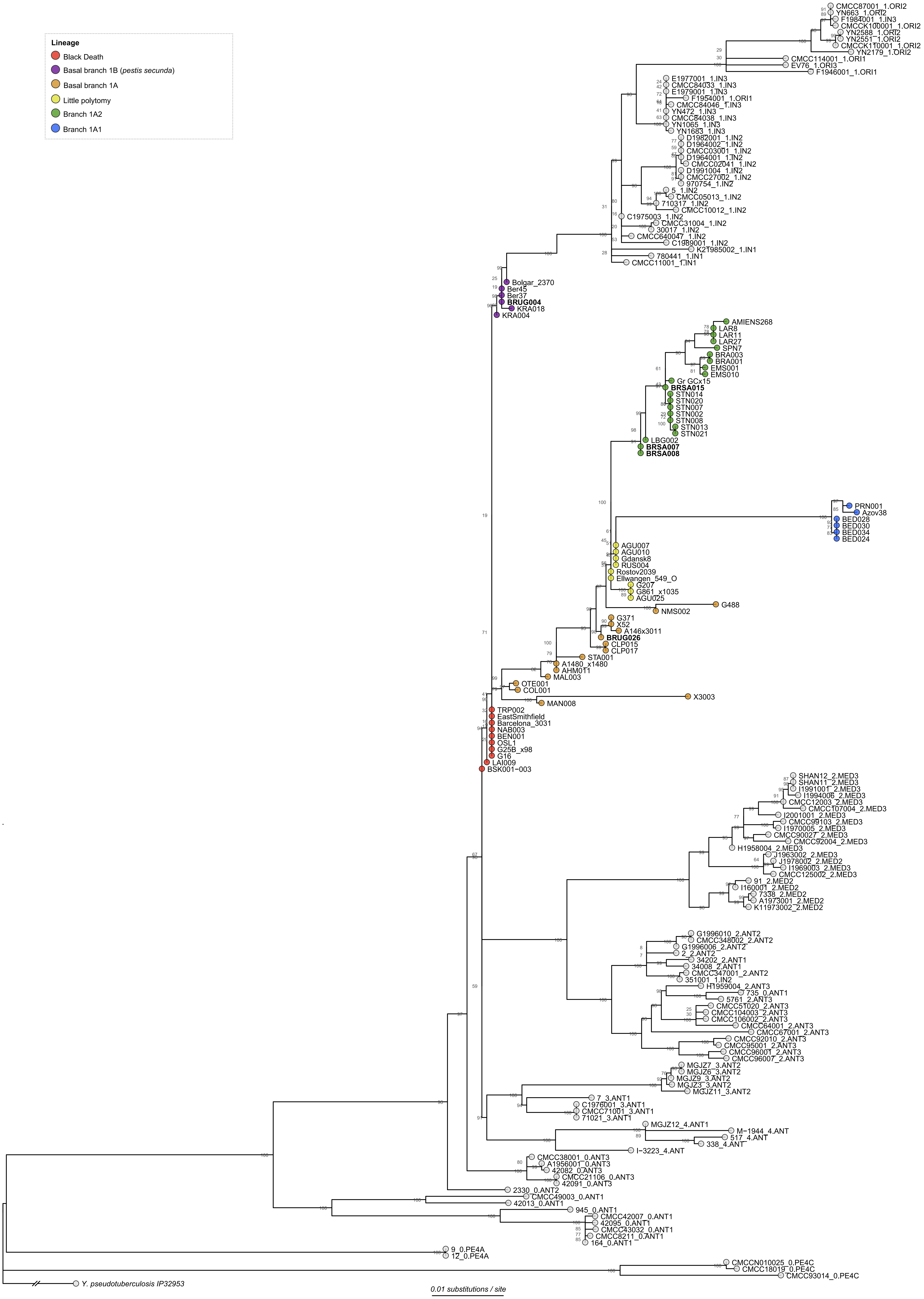

**Lineage**
Black Death
Basal branch 1B (*pestis secunda*)
Basal branch 1A
Little polytomy
Branch 1A2
Branch 1A1
CMCC87001_1.ORI2
91
YN663_1.ORI2
89
F1984001_1.IN3
97
CMCCK100001_1.ORI2
96
YN2588_1.ORI2
99
YN2551_1.ORI2
99
100
CMCCK110001_1.ORI2
YN2179_1.ORI2
29
30
CMCC114001_1.ORI1
100
EV76_1.ORI3
F1946001_1.ORI1
E1977001_1.IN3
24
CMCC84033_1.IN3
42
E1979001_1.IN3
72
96
F1954001_1.ORI1
64
18
CMCC84046_1.IN3
41
YN472_1.IN3
63
CMCC84038_1.IN3
100
YN1065_1.IN3
YN1683_1.IN3
D1982001_1.IN2
77
D1964002_1.IN2
59
CMCC03001_1.IN2
47
89
D1964001_1.IN2
99
CMCC02041_1.IN2
100
D1991004_1.IN2
81
CMCC27002_1.IN2
91
970754_1.IN2
96
5_1.IN2
100
CMCC05013_1.IN2
94
80
710317_1.IN2
99
31
CMCC10012_1.IN2
16
C1975003_1.IN2
CMCC31004_1.IN2
100
20
30017_1.IN2
100
CMCC640047_1.IN2
53
C1989001_1.IN2
K21985002_1.IN1
28
100
780441_1.IN1
CMCC11001_1.IN1
99
25
Bolgar_2370
19
Ber45
98
Ber37
**BRUG004**
96
63
KRA018
KRA004
AMIENS268
78
LAR8
78
96
LAR11
94
LAR27
SPN7
98
BRA003
99
BRA001
97
EMS001
81
61
EMS010
Gr GCx15
43
97
**BRSA015**
STN014
STN020
80
STN007
99
29
STN002
72
STN008
100
STN013
98
STN021
LBG002
91
**BRSA007**
**BRSA008**
100
19
97
PRN001
85
Azov38
100
BED028
92
BED030
77
BED034
83
BED024
61
45
51
AGU007
AGU010
91
45
Gdansk8
56
37
RUS004
Rostov2039
Ellwangen_549_O
97
G207
100
G861_x1035
89
AGU025
G488
100
98
NMS002
G371
90
X52
99
93
A146x3011
98
71
**BRUG026**
100
CLP015
99
CLP017
79
STA001
78
A1480_x1480
82
AHM011
MAL003
99
OTE001
97
79
COL001
41
X3003
99
100
MAN008
TRP002
32
EastSmithfield
16
Barcelona_3031
9
17
94
NAB003
BEN001
29
OSL1
G25B_x98
G16
LAI009
BSK001−003
SHAN12_2.MED3
87
SHAN11_2.MED3
98
I1991001_2.MED3
95
I1994006_2.MED3
91
100
CMCC12003_2.MED3
99
CMCC107004_2.MED3
77
I2001001_2.MED3
CMCC99103_2.MED3
100
99
I1970005_2.MED3
CMCC90027_2.MED3
95
97
CMCC92004_2.MED3
H1958004_2.MED3
99
J1963002_2.MED3
67
98
64
J1978002_2.MED2
99
100
I1969003_2.MED3
CMCC125002_2.MED3
100
91_2.MED2
92
I160001_2.MED2
99
7338_2.MED2
99
A1973001_2.MED2
99
98
K11973002_2.MED2
G1996010_2.ANT2
98
100
CMCC348002_2.ANT2
100
8
G1996006_2.ANT2
2_2.ANT2
7
34202_2.ANT1
99
100
34008_2.ANT1
CMCC347001_2.ANT2
100
351001_1.IN2
59
H1959004_2.ANT3
98
735_0.ANT1
100
100
5761_2.ANT3
98
CMCC51020_2.ANT3
25
CMCC104003_2.ANT3
30
97
98
CMCC106002_2.ANT3
100
CMCC64001_2.ANT3
CMCC67001_2.ANT3
100
CMCC92010_2.ANT3
100
CMCC95001_2.ANT3
100
CMCC96001_2.ANT3
100
CMCC96007_2.ANT3
MGJZ7_3.ANT2
96
MGJZ6_3.ANT2
76
MGJZ9_3.ANT2
92
MGJZ3_3.ANT2
100
MGJZ11_3.ANT2
100
7_3.ANT1
98
94
C1976001_3.ANT1
CMCC71001_3.ANT1
100
71021_3.ANT1
91
MGJZ12_4.ANT1
100
M−1944_4.ANT
89
517_4.ANT
100
100
338_4.ANT
I−3223_4.ANT
100
CMCC38001_0.ANT3
80
A1956001_0.ANT3
99
42082_0.ANT3
100
CMCC21106_0.ANT3
100
42091_0.ANT3
2330_0.ANT2
CMCC49003_0.ANT1
100
42013_0.ANT1
100
945_0.ANT1
100
CMCC42007_0.ANT1
100
42095_0.ANT1
85
CMCC43032_0.ANT1
77
CMCC8211_0.ANT1
85
164_0.ANT1
9_0.PE4A
100
12_0.PE4A
CMCCN010025_0.PE4C
100
CMCC18019_0.PE4C
100
CMCC93014_0.PE4C
*Y. pseudotuberculosis IP32953*
*0.01 substitutions / site*

### SI Appendix 3.3

#### SI Appendix 3.3: pathPhynder placements for BRSA006, BRUG009 and BRUG011.

##### BRSA006

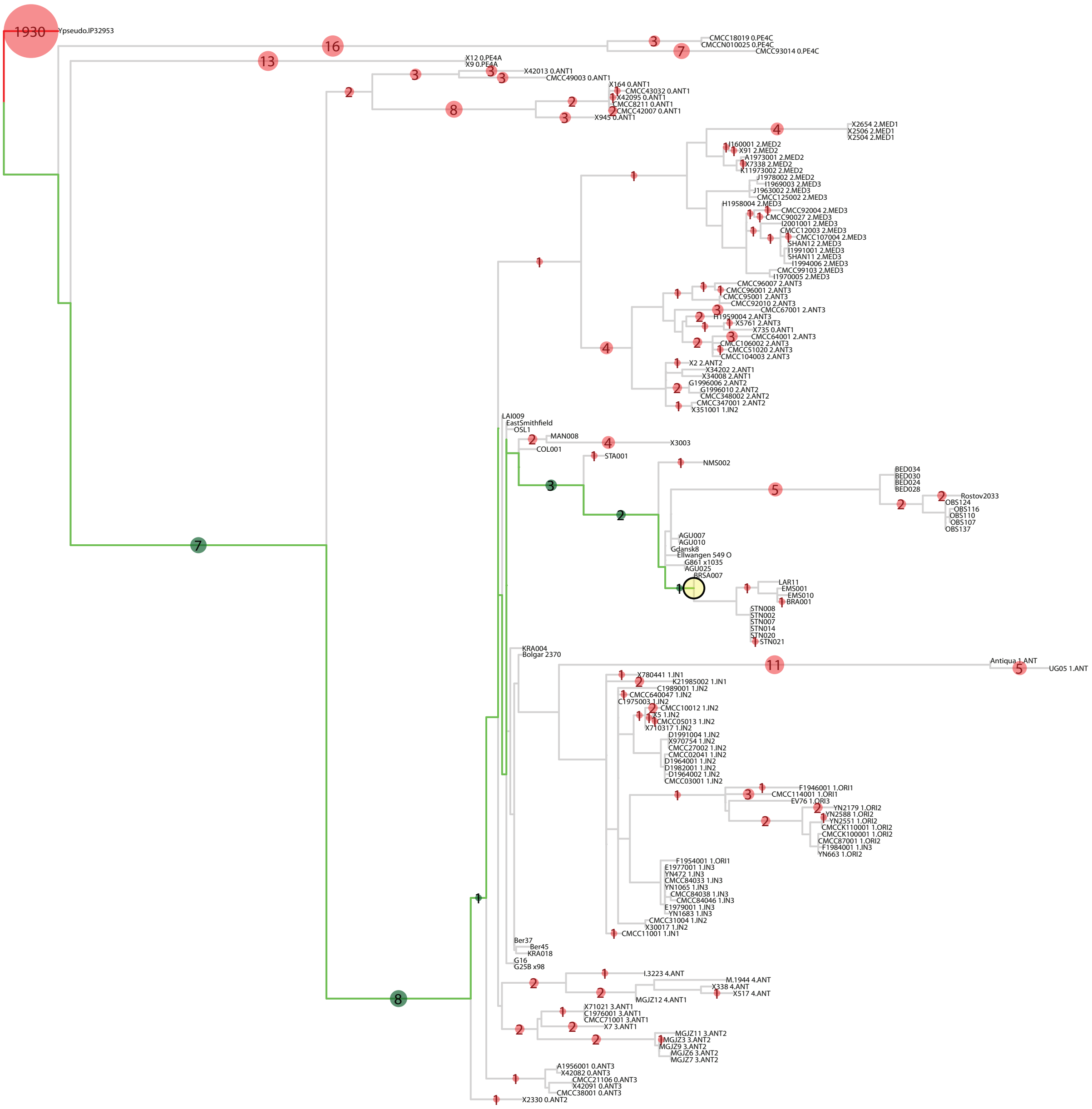


##### BRUG009

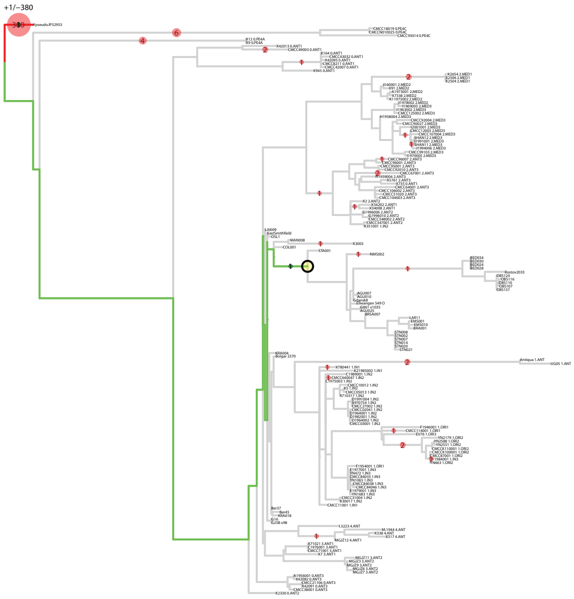


##### BRUG011

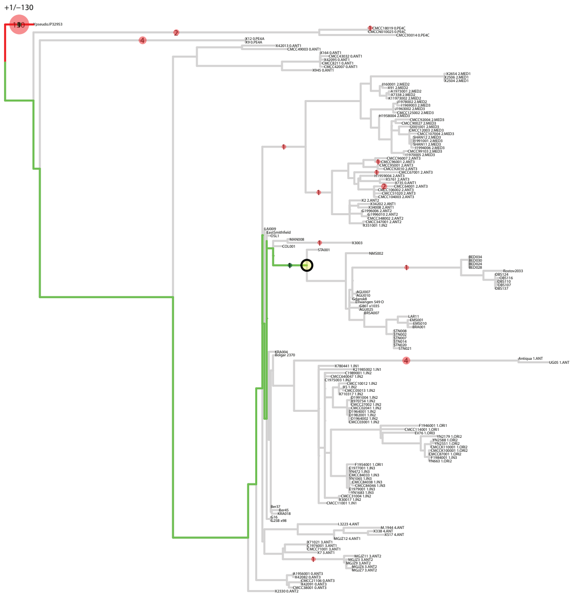
