## Supplementary material for "Bruges-la-Morte: The second plague pandemic in a medieval metropolis": SI Appendix 3.2

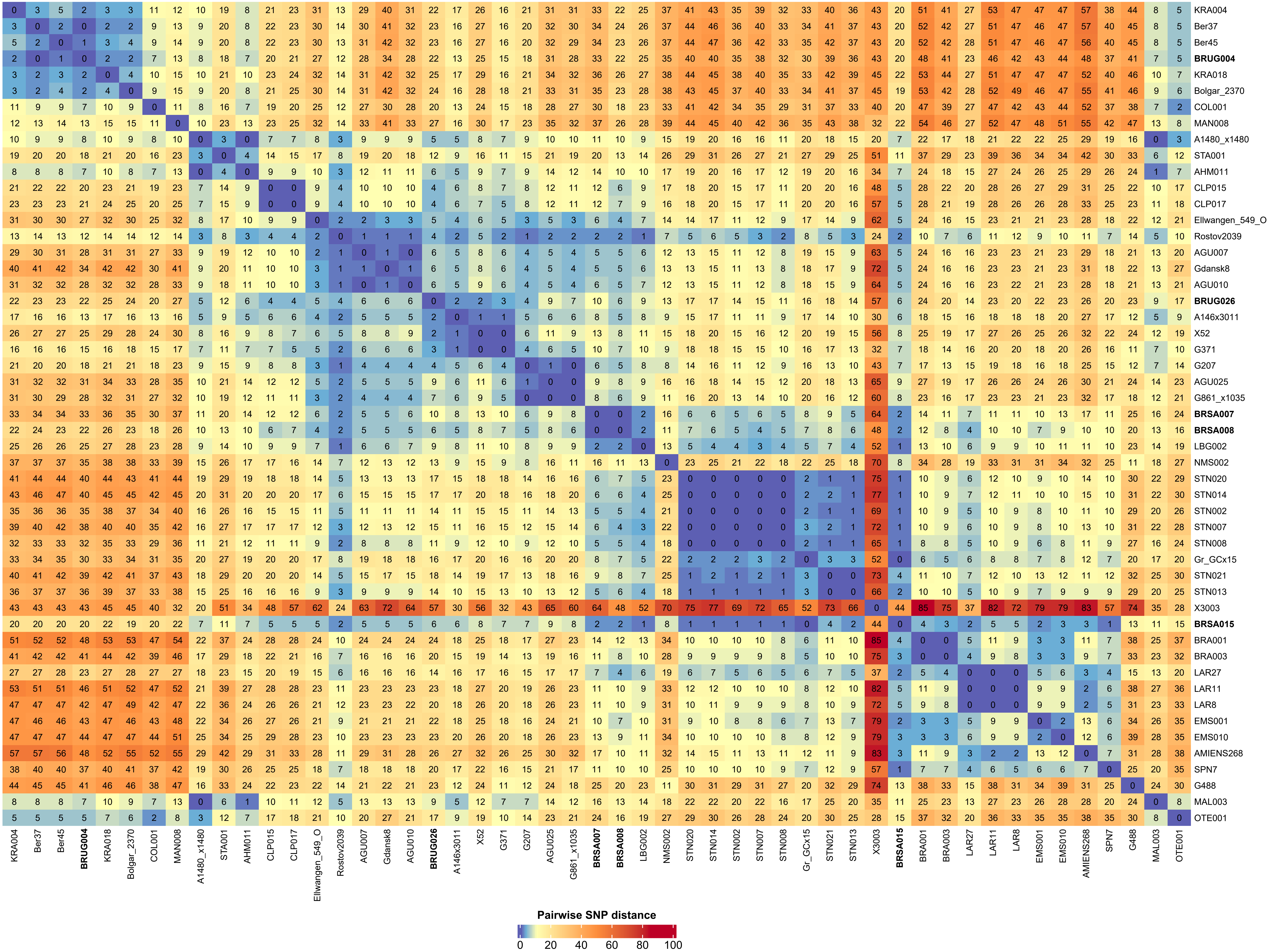

| | KRA004 | Ber37 | Ber45 | **BRUG004** | KRA018 | Bolgar_2370 | COL001 | MAN008 | A1480_x1480 | STA001 | AHM011 | CLP015 | CLP017 | Ellwangen_549_O | Rostov2039 | AGU007 | Gdansk8 | AGU010 | **BRUG026** | A146x3011 | X52 | G371 | G207 | AGU025 | G861_x1035 | **BRSA007** | **BRSA008** | LBG002 | NMS002 |
|---|---|---|---|---|---|---|---|---|---|---|---|---|---|---|---|---|---|---|---|---|---|---|---|---|---|---|---|---|---|
| KRA004 | 0 | 3 | 5 | 2 | 3 | 3 | 11 | 12 | 10 | 19 | 8 | 21 | 23 | 31 | 13 | 29 | 40 | 31 | 22 | 17 | 26 | 16 | 21 | 31 | 31 | 33 | 22 | 25 | 37 |
| Ber37 | 3 | 0 | 2 | 0 | 2 | 2 | 9 | 13 | 9 | 20 | 8 | 22 | 23 | 30 | 14 | 30 | 41 | 32 | 23 | 16 | 27 | 16 | 20 | 32 | 30 | 34 | 24 | 26 | 37 |
| Ber45 | 5 | 2 | 0 | 1 | 3 | 4 | 9 | 14 | 9 | 20 | 8 | 22 | 23 | 30 | 13 | 31 | 42 | 32 | 23 | 16 | 27 | 16 | 20 | 32 | 29 | 34 | 23 | 26 | 37 |
| **BRUG004** | 2 | 0 | 1 | 0 | 2 | 2 | 7 | 13 | 8 | 18 | 7 | 20 | 21 | 27 | 12 | 28 | 34 | 28 | 22 | 13 | 25 | 15 | 18 | 31 | 28 | 33 | 22 | 25 | 35 |
| KRA018 | 3 | 2 | 3 | 2 | 0 | 4 | 10 | 15 | 10 | 21 | 10 | 23 | 24 | 32 | 14 | 31 | 42 | 32 | 25 | 17 | 29 | 16 | 21 | 34 | 32 | 36 | 26 | 27 | 38 |
| Bolgar_2370 | 3 | 2 | 4 | 2 | 4 | 0 | 9 | 15 | 9 | 20 | 8 | 21 | 25 | 30 | 14 | 31 | 42 | 32 | 24 | 16 | 28 | 18 | 21 | 33 | 31 | 35 | 23 | 28 | 38 |
| COL001 | 11 | 9 | 9 | 7 | 10 | 9 | 0 | 11 | 8 | 16 | 7 | 19 | 20 | 25 | 12 | 27 | 30 | 28 | 20 | 13 | 24 | 15 | 18 | 28 | 27 | 30 | 18 | 23 | 33 |
| MAN008 | 12 | 13 | 14 | 13 | 15 | 15 | 11 | 0 | 10 | 23 | 13 | 23 | 25 | 32 | 14 | 33 | 41 | 33 | 27 | 16 | 30 | 17 | 23 | 35 | 32 | 37 | 26 | 28 | 39 |
| A1480_x1480 | 10 | 9 | 9 | 8 | 10 | 9 | 8 | 10 | 0 | 3 | 0 | 7 | 7 | 8 | 3 | 9 | 9 | 9 | 5 | 5 | 8 | 7 | 9 | 10 | 10 | 11 | 10 | 9 | 15 |
| STA001 | 19 | 20 | 20 | 18 | 21 | 20 | 16 | 23 | 3 | 0 | 4 | 14 | 15 | 17 | 8 | 19 | 20 | 18 | 12 | 9 | 16 | 11 | 15 | 21 | 19 | 20 | 13 | 14 | 26 |
| AHM011 | 8 | 8 | 8 | 7 | 10 | 8 | 7 | 13 | 0 | 4 | 0 | 9 | 9 | 10 | 3 | 12 | 11 | 11 | 6 | 5 | 9 | 7 | 9 | 14 | 12 | 14 | 10 | 10 | 17 |
| CLP015 | 21 | 22 | 22 | 20 | 23 | 21 | 19 | 23 | 7 | 14 | 9 | 0 | 0 | 9 | 4 | 10 | 10 | 10 | 4 | 6 | 8 | 7 | 8 | 12 | 11 | 12 | 6 | 9 | 17 |
| CLP017 | 23 | 23 | 23 | 21 | 24 | 25 | 20 | 25 | 7 | 15 | 9 | 0 | 0 | 9 | 4 | 10 | 10 | 10 | 4 | 6 | 7 | 5 | 8 | 12 | 11 | 12 | 7 | 9 | 16 |
| Ellwangen_549_O | 31 | 30 | 30 | 27 | 32 | 30 | 25 | 32 | 8 | 17 | 10 | 9 | 9 | 0 | 2 | 2 | 3 | 3 | 5 | 4 | 6 | 5 | 3 | 5 | 3 | 6 | 4 | 7 | 14 |
| Rostov2039 | 13 | 14 | 13 | 12 | 14 | 14 | 12 | 14 | 3 | 8 | 3 | 4 | 4 | 2 | 0 | 1 | 1 | 1 | 4 | 2 | 5 | 2 | 1 | 2 | 2 | 2 | 2 | 1 | 7 |
| AGU007 | 29 | 30 | 31 | 28 | 31 | 31 | 27 | 33 | 9 | 19 | 12 | 10 | 10 | 2 | 1 | 0 | 1 | 0 | 6 | 5 | 8 | 6 | 4 | 5 | 4 | 5 | 5 | 6 | 12 |
| Gdansk8 | 40 | 41 | 42 | 34 | 42 | 42 | 30 | 41 | 9 | 20 | 11 | 10 | 10 | 3 | 1 | 1 | 0 | 1 | 6 | 5 | 8 | 6 | 4 | 5 | 4 | 5 | 5 | 6 | 13 |
| AGU010 | 31 | 32 | 32 | 28 | 32 | 32 | 28 | 33 | 9 | 18 | 11 | 10 | 10 | 3 | 1 | 0 | 1 | 0 | 6 | 5 | 9 | 6 | 4 | 5 | 4 | 6 | 5 | 7 | 12 |
| **BRUG026** | 22 | 23 | 23 | 22 | 25 | 24 | 20 | 27 | 5 | 12 | 6 | 4 | 4 | 5 | 4 | 6 | 6 | 6 | 0 | 2 | 2 | 3 | 4 | 9 | 7 | 10 | 6 | 9 | 13 |
| A146x3011 | 17 | 16 | 16 | 13 | 17 | 16 | 13 | 16 | 5 | 9 | 5 | 6 | 6 | 4 | 2 | 5 | 5 | 5 | 2 | 0 | 1 | 1 | 5 | 6 | 6 | 8 | 5 | 8 | 9 |
| X52 | 26 | 27 | 27 | 25 | 29 | 28 | 24 | 30 | 8 | 16 | 9 | 8 | 7 | 6 | 5 | 8 | 8 | 9 | 2 | 1 | 0 | 0 | 6 | 11 | 9 | 13 | 8 | 11 | 15 |
| G371 | 16 | 16 | 16 | 15 | 16 | 18 | 15 | 17 | 7 | 11 | 7 | 7 | 5 | 5 | 2 | 6 | 6 | 6 | 3 | 1 | 0 | 0 | 4 | 6 | 5 | 10 | 7 | 10 | 9 |
| G207 | 21 | 20 | 20 | 18 | 21 | 21 | 18 | 23 | 9 | 15 | 9 | 8 | 8 | 3 | 1 | 4 | 4 | 4 | 4 | 5 | 6 | 4 | 0 | 1 | 0 | 6 | 5 | 8 | 8 |
| AGU025 | 31 | 32 | 32 | 31 | 34 | 33 | 28 | 35 | 10 | 21 | 14 | 12 | 12 | 5 | 2 | 5 | 5 | 5 | 9 | 6 | 11 | 6 | 1 | 0 | 0 | 9 | 8 | 9 | 16 |
| G861_x1035 | 31 | 30 | 29 | 28 | 32 | 31 | 27 | 32 | 10 | 19 | 12 | 11 | 11 | 3 | 2 | 4 | 4 | 4 | 7 | 6 | 9 | 5 | 0 | 0 | 0 | 8 | 6 | 9 | 11 |
| **BRSA007** | 33 | 34 | 34 | 33 | 36 | 35 | 30 | 37 | 11 | 20 | 14 | 12 | 12 | 6 | 2 | 5 | 5 | 6 | 10 | 8 | 13 | 10 | 6 | 9 | 8 | 0 | 0 | 2 | 16 |
| **BRSA008** | 22 | 24 | 23 | 22 | 26 | 23 | 18 | 26 | 10 | 13 | 10 | 6 | 7 | 4 | 2 | 5 | 5 | 5 | 6 | 5 | 8 | 7 | 5 | 8 | 6 | 0 | 0 | 2 | 11 |
| LBG002 | 25 | 26 | 26 | 25 | 27 | 28 | 23 | 28 | 9 | 14 | 10 | 9 | 9 | 7 | 1 | 6 | 6 | 7 | 9 | 8 | 11 | 10 | 8 | 9 | 9 | 2 | 2 | 0 | 13 |
| NMS002 | 37 | 37 | 37 | 35 | 38 | 38 | 33 | 39 | 15 | 26 | 17 | 17 | 16 | 14 | 7 | 12 | 13 | 12 | 13 | 9 | 15 | 9 | 8 | 16 | 11 | 16 | 11 | 13 | 0 |
| STN020 | 41 | 44 | 44 | 40 | 44 | 43 | 41 | 44 | 19 | 29 | 19 | 18 | 18 | 14 | 5 | 13 | 13 | 13 | 17 | 15 | 18 | 18 | 14 | 16 | 16 | 6 | 7 | 5 | 23 |
| STN014 | 43 | 46 | 47 | 40 | 45 | 45 | 42 | 45 | 20 | 31 | 20 | 20 | 20 | 17 | 6 | 15 | 15 | 15 | 17 | 17 | 20 | 18 | 16 | 18 | 20 | 6 | 6 | 4 | 25 |
| STN002 | 35 | 36 | 36 | 35 | 38 | 37 | 34 | 40 | 16 | 26 | 16 | 15 | 15 | 11 | 5 | 11 | 11 | 11 | 14 | 11 | 15 | 15 | 11 | 14 | 13 | 5 | 5 | 4 | 21 |
| STN007 | 39 | 40 | 42 | 38 | 40 | 40 | 35 | 42 | 16 | 27 | 17 | 17 | 17 | 12 | 3 | 12 | 13 | 12 | 15 | 11 | 16 | 15 | 12 | 15 | 14 | 6 | 4 | 3 | 22 |
| STN008 | 32 | 33 | 33 | 32 | 35 | 33 | 29 | 36 | 11 | 21 | 12 | 11 | 11 | 9 | 2 | 8 | 8 | 8 | 11 | 9 | 12 | 10 | 9 | 12 | 10 | 5 | 5 | 4 | 18 |
| Gr_GCx15 | 33 | 34 | 35 | 30 | 33 | 34 | 31 | 35 | 20 | 27 | 19 | 20 | 20 | 17 | 8 | 19 | 18 | 18 | 16 | 17 | 20 | 16 | 16 | 20 | 20 | 8 | 7 | 5 | 22 |
| STN021 | 40 | 41 | 42 | 39 | 42 | 41 | 37 | 43 | 18 | 29 | 20 | 20 | 20 | 14 | 5 | 15 | 17 | 15 | 18 | 14 | 19 | 17 | 13 | 18 | 16 | 9 | 8 | 7 | 25 |
| STN013 | 36 | 37 | 37 | 36 | 39 | 37 | 33 | 38 | 15 | 25 | 16 | 16 | 16 | 9 | 3 | 9 | 9 | 9 | 14 | 10 | 15 | 13 | 10 | 13 | 12 | 5 | 6 | 4 | 18 |
| X3003 | 43 | 43 | 43 | 43 | 45 | 45 | 40 | 32 | 20 | 51 | 34 | 48 | 57 | 62 | 24 | 63 | 72 | 64 | 57 | 30 | 56 | 32 | 43 | 65 | 60 | 64 | 48 | 52 | 70 |
| **BRSA015** | 20 | 20 | 20 | 20 | 22 | 19 | 20 | 22 | 7 | 11 | 7 | 5 | 5 | 5 | 2 | 5 | 5 | 5 | 6 | 6 | 8 | 7 | 7 | 9 | 8 | 2 | 2 | 1 | 8 |
| BRA001 | 51 | 52 | 52 | 48 | 53 | 53 | 47 | 54 | 22 | 37 | 24 | 28 | 28 | 24 | 10 | 24 | 24 | 24 | 24 | 18 | 25 | 18 | 17 | 27 | 23 | 14 | 12 | 13 | 34 |
| BRA003 | 41 | 42 | 42 | 41 | 44 | 42 | 39 | 46 | 17 | 29 | 18 | 22 | 21 | 16 | 7 | 16 | 16 | 16 | 20 | 15 | 19 | 14 | 13 | 19 | 16 | 11 | 8 | 10 | 28 |
| LAR27 | 27 | 27 | 28 | 23 | 27 | 28 | 27 | 27 | 18 | 23 | 15 | 20 | 19 | 15 | 6 | 16 | 16 | 16 | 14 | 16 | 17 | 16 | 15 | 17 | 17 | 7 | 4 | 6 | 19 |
| LAR11 | 53 | 51 | 51 | 46 | 51 | 52 | 47 | 52 | 21 | 39 | 27 | 28 | 28 | 23 | 11 | 23 | 23 | 23 | 23 | 18 | 27 | 20 | 19 | 26 | 23 | 11 | 10 | 9 | 33 |
| LAR8 | 47 | 47 | 47 | 42 | 47 | 49 | 42 | 47 | 22 | 36 | 24 | 26 | 26 | 21 | 12 | 23 | 23 | 22 | 20 | 18 | 26 | 20 | 18 | 26 | 23 | 11 | 10 | 9 | 31 |
| EMS001 | 47 | 46 | 46 | 43 | 47 | 46 | 43 | 48 | 22 | 34 | 26 | 27 | 26 | 21 | 9 | 21 | 21 | 21 | 22 | 18 | 25 | 18 | 16 | 24 | 21 | 10 | 7 | 10 | 31 |
| EMS010 | 47 | 47 | 47 | 44 | 47 | 47 | 44 | 51 | 25 | 34 | 25 | 29 | 28 | 23 | 10 | 23 | 23 | 23 | 23 | 20 | 26 | 20 | 18 | 26 | 23 | 13 | 9 | 11 | 34 |
| AMIENS268 | 57 | 57 | 56 | 48 | 52 | 55 | 52 | 55 | 29 | 42 | 29 | 31 | 33 | 28 | 11 | 29 | 31 | 28 | 26 | 27 | 32 | 26 | 25 | 30 | 32 | 17 | 10 | 11 | 32 |
| SPN7 | 38 | 40 | 40 | 37 | 40 | 41 | 37 | 42 | 19 | 30 | 26 | 25 | 25 | 18 | 7 | 18 | 18 | 18 | 20 | 17 | 22 | 16 | 15 | 21 | 17 | 11 | 10 | 10 | 25 |
| G488 | 44 | 45 | 45 | 41 | 46 | 46 | 38 | 47 | 16 | 33 | 24 | 22 | 23 | 22 | 14 | 21 | 22 | 21 | 23 | 12 | 24 | 11 | 12 | 24 | 18 | 25 | 20 | 23 | 11 |
| MAL003 | 8 | 8 | 8 | 7 | 10 | 9 | 7 | 13 | 0 | 6 | 1 | 10 | 11 | 12 | 5 | 13 | 13 | 13 | 9 | 5 | 12 | 7 | 7 | 14 | 12 | 16 | 13 | 14 | 18 |
| OTE001 | 5 | 5 | 5 | 5 | 7 | 6 | 2 | 8 | 3 | 12 | 7 | 17 | 18 | 21 | 10 | 20 | 27 | 21 | 17 | 9 | 19 | 10 | 14 | 23 | 21 | 24 | 16 | 19 | 27 |

| | STN020 | STN014 | STN002 | STN007 | STN008 | Gr_GCx15 | STN021 | STN013 | X3003 | **BRSA015** | BRA001 | BRA003 | LAR27 | LAR11 | LAR8 | EMS001 | EMS010 | AMIENS268 | SPN7 | G488 | MAL003 | OTE001 |
|---|---|---|---|---|---|---|---|---|---|---|---|---|---|---|---|---|---|---|---|---|---|---|
| KRA004 | 41 | 43 | 35 | 39 | 32 | 33 | 40 | 36 | 43 | 20 | 51 | 41 | 27 | 53 | 47 | 47 | 47 | 57 | 38 | 44 | 8 | 5 |
| Ber37 | 44 | 46 | 36 | 40 | 33 | 34 | 41 | 37 | 43 | 20 | 52 | 42 | 27 | 51 | 47 | 46 | 47 | 57 | 40 | 45 | 8 | 5 |
| Ber45 | 44 | 47 | 36 | 42 | 33 | 35 | 42 | 37 | 43 | 20 | 52 | 42 | 28 | 51 | 47 | 46 | 47 | 56 | 40 | 45 | 8 | 5 |
| **BRUG004** | 40 | 40 | 35 | 38 | 32 | 30 | 39 | 36 | 43 | 20 | 48 | 41 | 23 | 46 | 42 | 43 | 44 | 48 | 37 | 41 | 7 | 5 |
| KRA018 | 44 | 45 | 38 | 40 | 35 | 33 | 42 | 39 | 45 | 22 | 53 | 44 | 27 | 51 | 47 | 47 | 47 | 52 | 40 | 46 | 10 | 7 |
| Bolgar_2370 | 43 | 45 | 37 | 40 | 33 | 34 | 41 | 37 | 45 | 19 | 53 | 42 | 28 | 52 | 49 | 46 | 47 | 55 | 41 | 46 | 9 | 6 |
| COL001 | 41 | 42 | 34 | 35 | 29 | 31 | 37 | 33 | 40 | 20 | 47 | 39 | 27 | 47 | 42 | 43 | 44 | 52 | 37 | 38 | 7 | 2 |
| MAN008 | 44 | 45 | 40 | 42 | 36 | 35 | 43 | 38 | 32 | 22 | 54 | 46 | 27 | 52 | 47 | 48 | 51 | 55 | 42 | 47 | 13 | 8 |
| A1480_x1480 | 19 | 20 | 16 | 16 | 11 | 20 | 18 | 15 | 20 | 7 | 22 | 17 | 18 | 21 | 22 | 22 | 25 | 29 | 19 | 16 | 0 | 3 |
| STA001 | 29 | 31 | 26 | 27 | 21 | 27 | 29 | 25 | 51 | 11 | 37 | 29 | 23 | 39 | 36 | 34 | 34 | 42 | 30 | 33 | 6 | 12 |
| AHM011 | 19 | 20 | 16 | 17 | 12 | 19 | 20 | 16 | 34 | 7 | 24 | 18 | 15 | 27 | 24 | 26 | 25 | 29 | 26 | 24 | 1 | 7 |
| CLP015 | 18 | 20 | 15 | 17 | 11 | 20 | 20 | 16 | 48 | 5 | 28 | 22 | 20 | 28 | 26 | 27 | 29 | 31 | 25 | 22 | 10 | 17 |
| CLP017 | 18 | 20 | 15 | 17 | 11 | 20 | 20 | 16 | 57 | 5 | 28 | 21 | 19 | 28 | 26 | 26 | 28 | 33 | 25 | 23 | 11 | 18 |
| Ellwangen_549_O | 14 | 17 | 11 | 12 | 9 | 17 | 14 | 9 | 62 | 5 | 24 | 16 | 15 | 23 | 21 | 21 | 23 | 28 | 18 | 22 | 12 | 21 |
| Rostov2039 | 5 | 6 | 5 | 3 | 2 | 8 | 5 | 3 | 24 | 2 | 10 | 7 | 6 | 11 | 12 | 9 | 10 | 11 | 7 | 14 | 5 | 10 |
| AGU007 | 13 | 15 | 11 | 12 | 8 | 19 | 15 | 9 | 63 | 5 | 24 | 16 | 16 | 23 | 23 | 21 | 23 | 29 | 18 | 21 | 13 | 20 |
| Gdansk8 | 13 | 15 | 11 | 13 | 8 | 18 | 17 | 9 | 72 | 5 | 24 | 16 | 16 | 23 | 23 | 21 | 23 | 31 | 18 | 22 | 13 | 27 |
| AGU010 | 13 | 15 | 11 | 12 | 8 | 18 | 15 | 9 | 64 | 5 | 24 | 16 | 16 | 23 | 22 | 21 | 23 | 28 | 18 | 21 | 13 | 21 |
| **BRUG026** | 17 | 17 | 14 | 15 | 11 | 16 | 18 | 14 | 57 | 6 | 24 | 20 | 14 | 23 | 20 | 22 | 23 | 26 | 20 | 23 | 9 | 17 |
| A146x3011 | 15 | 17 | 11 | 11 | 9 | 17 | 14 | 10 | 30 | 6 | 18 | 15 | 16 | 18 | 18 | 18 | 20 | 27 | 17 | 12 | 5 | 9 |
| X52 | 18 | 20 | 15 | 16 | 12 | 20 | 19 | 15 | 56 | 8 | 25 | 19 | 17 | 27 | 26 | 25 | 26 | 32 | 22 | 24 | 12 | 19 |
| G371 | 18 | 18 | 15 | 15 | 10 | 16 | 17 | 13 | 32 | 7 | 18 | 14 | 16 | 20 | 20 | 18 | 20 | 26 | 16 | 11 | 7 | 10 |
| G207 | 14 | 16 | 11 | 12 | 9 | 16 | 13 | 10 | 43 | 7 | 17 | 13 | 15 | 19 | 18 | 16 | 18 | 25 | 15 | 12 | 7 | 14 |
| AGU025 | 16 | 18 | 14 | 15 | 12 | 20 | 18 | 13 | 65 | 9 | 27 | 19 | 17 | 26 | 26 | 24 | 26 | 30 | 21 | 24 | 14 | 23 |
| G861_x1035 | 16 | 20 | 13 | 14 | 10 | 20 | 16 | 12 | 60 | 8 | 23 | 16 | 17 | 23 | 23 | 21 | 23 | 32 | 17 | 18 | 12 | 21 |
| **BRSA007** | 6 | 6 | 5 | 6 | 5 | 8 | 9 | 5 | 64 | 2 | 14 | 11 | 7 | 11 | 11 | 10 | 13 | 17 | 11 | 25 | 16 | 24 |
| **BRSA008** | 7 | 6 | 5 | 4 | 5 | 7 | 8 | 6 | 48 | 2 | 12 | 8 | 4 | 10 | 10 | 7 | 9 | 10 | 10 | 20 | 13 | 16 |
| LBG002 | 5 | 4 | 4 | 3 | 4 | 5 | 7 | 4 | 52 | 1 | 13 | 10 | 6 | 9 | 9 | 10 | 11 | 11 | 10 | 23 | 14 | 19 |
| NMS002 | 23 | 25 | 21 | 22 | 18 | 22 | 25 | 18 | 70 | 8 | 34 | 28 | 19 | 33 | 31 | 31 | 34 | 32 | 25 | 11 | 18 | 27 |
| STN020 | 0 | 0 | 0 | 0 | 0 | 2 | 1 | 1 | 75 | 1 | 10 | 9 | 6 | 12 | 10 | 9 | 10 | 14 | 10 | 30 | 22 | 29 |
| STN014 | 0 | 0 | 0 | 0 | 0 | 2 | 2 | 1 | 77 | 1 | 10 | 9 | 7 | 12 | 11 | 10 | 10 | 15 | 10 | 31 | 22 | 30 |
| STN002 | 0 | 0 | 0 | 0 | 0 | 2 | 1 | 1 | 69 | 1 | 10 | 9 | 5 | 10 | 9 | 8 | 10 | 11 | 10 | 29 | 20 | 26 |
| STN007 | 0 | 0 | 0 | 0 | 0 | 3 | 2 | 1 | 72 | 1 | 10 | 9 | 6 | 10 | 9 | 8 | 10 | 13 | 10 | 31 | 22 | 28 |
| STN008 | 0 | 0 | 0 | 0 | 0 | 2 | 1 | 1 | 65 | 1 | 8 | 8 | 5 | 10 | 9 | 6 | 8 | 11 | 9 | 27 | 16 | 24 |
| Gr_GCx15 | 2 | 2 | 2 | 3 | 2 | 0 | 3 | 3 | 52 | 0 | 6 | 5 | 6 | 8 | 8 | 7 | 8 | 12 | 7 | 20 | 17 | 20 |
| STN021 | 1 | 2 | 1 | 2 | 1 | 3 | 0 | 0 | 73 | 4 | 11 | 10 | 7 | 12 | 10 | 13 | 12 | 11 | 12 | 32 | 25 | 30 |
| STN013 | 1 | 1 | 1 | 1 | 1 | 3 | 0 | 0 | 66 | 2 | 10 | 10 | 5 | 10 | 9 | 7 | 9 | 9 | 9 | 29 | 20 | 25 |
| X3003 | 75 | 77 | 69 | 72 | 65 | 52 | 73 | 66 | 0 | 44 | 85 | 75 | 37 | 82 | 72 | 79 | 79 | 83 | 57 | 74 | 35 | 28 |
| **BRSA015** | 1 | 1 | 1 | 1 | 1 | 0 | 4 | 2 | 44 | 0 | 4 | 3 | 2 | 5 | 5 | 2 | 3 | 3 | 1 | 13 | 11 | 15 |
| BRA001 | 10 | 10 | 10 | 10 | 8 | 6 | 11 | 10 | 85 | 4 | 0 | 0 | 5 | 11 | 9 | 3 | 3 | 11 | 7 | 38 | 25 | 37 |
| BRA003 | 9 | 9 | 9 | 9 | 8 | 5 | 10 | 10 | 75 | 3 | 0 | 0 | 4 | 9 | 8 | 3 | 3 | 9 | 7 | 33 | 23 | 32 |
| LAR27 | 6 | 7 | 5 | 6 | 5 | 6 | 7 | 5 | 37 | 2 | 5 | 4 | 0 | 0 | 0 | 5 | 6 | 3 | 4 | 15 | 13 | 20 |
| LAR11 | 12 | 12 | 10 | 10 | 10 | 8 | 12 | 10 | 82 | 5 | 11 | 9 | 0 | 0 | 0 | 9 | 9 | 2 | 6 | 38 | 27 | 36 |
| LAR8 | 10 | 11 | 9 | 9 | 9 | 8 | 10 | 9 | 72 | 5 | 9 | 8 | 0 | 0 | 0 | 9 | 9 | 2 | 5 | 31 | 23 | 33 |
| EMS001 | 9 | 10 | 8 | 8 | 6 | 7 | 13 | 7 | 79 | 2 | 3 | 3 | 5 | 9 | 9 | 0 | 2 | 13 | 6 | 34 | 26 | 35 |
| EMS010 | 10 | 10 | 10 | 10 | 8 | 8 | 12 | 9 | 79 | 3 | 3 | 3 | 6 | 9 | 9 | 2 | 0 | 12 | 6 | 39 | 28 | 35 |
| AMIENS268 | 14 | 15 | 11 | 13 | 11 | 12 | 11 | 9 | 83 | 3 | 11 | 9 | 3 | 2 | 2 | 13 | 12 | 0 | 7 | 31 | 28 | 38 |
| SPN7 | 10 | 10 | 10 | 10 | 9 | 7 | 12 | 9 | 57 | 1 | 7 | 7 | 4 | 6 | 5 | 6 | 6 | 7 | 0 | 25 | 20 | 35 |
| G488 | 30 | 31 | 29 | 31 | 27 | 20 | 32 | 29 | 74 | 13 | 38 | 33 | 15 | 38 | 31 | 34 | 39 | 31 | 25 | 0 | 24 | 30 |
| MAL003 | 22 | 22 | 20 | 22 | 16 | 17 | 25 | 20 | 35 | 11 | 25 | 23 | 13 | 27 | 23 | 26 | 28 | 28 | 20 | 24 | 0 | 8 |
| OTE001 | 29 | 30 | 26 | 28 | 24 | 20 | 30 | 25 | 28 | 15 | 37 | 32 | 20 | 36 | 33 | 35 | 35 | 38 | 35 | 30 | 8 | 0 |
